# A combinatorial code for Cajal-Retzius cell specification in human cerebral organoids

**DOI:** 10.64898/2026.12.13.773689

**Authors:** Elena Ramis-Bravo, Idris Salmon, Francesca Sgualdino, Abdel Rahman Abdel Fattah, Suresh Poovathingal, Kristofer Davie, Adrian Ranga

## Abstract

Cajal Retzius (CR) cells are one of the earliest born neurons during brain development and serve as key regulators of cortical organization. However, CR cell heterogeneity remains poorly characterized in humans, and their identity has remained ambiguous. Notably, this population is often misannotated in reference transcriptomic datasets. Here, we used immunohistochemistry and scRNAseq analysis to identify a CR population in human cerebral organoids and resolve CR population heterogeneity. We identify a previously unreported progenitor state in humans and three subpopulations distinguished by TP73, MEIS2, PBX3 and NFIX expression. We identify this CR cell population across human fetal brain and cerebral organoid atlases, where it shows strong transcriptional similarity to our identified CR cells and where similar CR subpopulation heterogeneity is resolved. Our results demonstrate that cerebral organoids recapitulate key features of human CR cells, including marker expression, heterogeneity, and transcriptional identity. Together, these results provide a comprehensive framework for studying human CR cells and their role in cortical development.

## Introduction

During embryonic development, Cajal Retzius (CR) cells are one of the earliest-born neurons (Marin-Padilla and Marin-Padilla, 1982; Hevner *et al.*, 2003), but exist mainly as a transient population between the formation of the telencephalic vesicles and the end of cortical development (5.5 postconceptional week (PCW)/Carnegie Stage 16 to 28 PCW) in humans (Meyer *et al.*, 2000). CR cells are primarily known for their production of Reelin, an extracellular matrix glycoprotein which guides glutamatergic neuron migration and generates cortical layer formation in the developing cortex (Rice and Curran, 2001; Soriano and Del Río, 2005). These cells have also been shown to play other key roles during cortical development, from controlling the patterning and growth of cortical areas to synaptogenesis (Anstötz *et al.*, 2014; Barber *et al.*, 2015; Causeret *et al.*, 2021). Aberrant CR cell positioning has been implicated in mouse models of cortical malformation such as dystroglycanopathies (Booler *et al.*, 2016).

CR cells have been conventionally characterized in mouse and humans by co-expression of Reln and Tbr1 (Hevner *et al.*, 2001; Meyer *et al.*, 2002). Beyond this core Reln/Tbr1 signature, additional pan-CR markers such as Calb2, Nhlh2, Lhx5, Barhl2 & Nr2f2 have also been established for mouse CR cells (Miquelajáuregui *et al.*, 2010; Causeret *et al.*, 2021; Moreau *et al.*, 2021). In addition to these positive markers, CR are characterized by the absence of Foxg1, whose expression represses CR fate specification (Hanashima *et al.*, 2004). The location of CR cells along the medio-lateral axis of the marginal zone, which has been suggested to be linked to their niche of origin (López-Mengual *et al.*, 2022), has led to a more refined molecular characterizations. Indeed, CR cells migrate tangentially from niches in the developing telencephalon located outside of the cortex, broadly classified as medial (cortical hem, septum, and thalamic eminence) or lateral (ventral pallium) (Meyer *et al.*, 2002; Takiguchi-Hayashi *et al.*, 2004; Bielle *et al.*, 2005; Hanashima *et al.*, 2007; Griveau *et al.*, 2010; Ruiz-Reig *et al.*, 2017). The medial subtype is marked by expression of Tp73 while the lateral subtype is characterized by the absence of this marker (Moreau *et al.*, 2021). Medial CR cells have been additionally identified via Lhx1, Cacna2d, Ebf3, Cdkn1a markers, while lateral CR cells have been characterized by high levels of Calb2 and Meis2 (Moreau *et al.*, 2021; Elorriaga, Pierani and Causeret, 2023). As such, CR cells may be understood as a transcriptionally heterogeneous population which can be further defined as being composed of different cellular subpopulations.

Further transcriptomic characterization via scRNAseq has refined this classification of murine CR cells into three subpopulations: a Tp73+/Nfib+/Nfix+ subpopulation confirmed by lineage tracing to be cortical hem-derived, a Tp73+/Pbx3+ subpopulation inferred to derive from the septum/thalamic eminence, and a Tp73-/Meis2+ population derived from the ventral pallium (Moreau *et al.*, 2021). In addition to these subpopulations, a progenitor-like population giving rise to CR cells has been identified in the mouse cortex. These progenitors have been characterized by the expression of Vim, Dkk3, and Rspo1-3, with the majority of these cells expressing Sox2, Eomes and some also express Reln (Loo *et al.*, 2019), suggesting the existence of transition state between CR progenitors and mature CR cells.

Due to the inaccessibility of the human developing brain, characterization of these cells in humans has been limited to a small number of studies of fetal tissue. Based on these limited studies, a transient population of CR cells has been identified, which are present from early cortical stages at PCW 5.5-6 (CS16) and start disappearing around midgestation (PCW 20), to be replaced around midgestation by a permanent CR cell population (Meyer and González-Gómez, 2018a, 2018b). A human-specific feature of transient CR cells is their local generation in the cortical ventricular zone at early timepoints around CS16 to CS20 (Meyer *et al.*, 2000; Meyer and González-Gómez, 2018a). Indeed, the first locally-derived RELN+TBR1+TP73- transient CR cells have been identified based on histological studies in the emerging preplate or marginal zone (González-gómez and Meyer, 2014). Conversely, a second stream of transient CR cells have been proposed to originate from extracortical structures, with the cortical hem thought to represent the major source producing CR cells expressing RELN+TBR1+TP73+ from CS21 (PCW8) and massive production occurring at CS22-CS23 (Meyer *et al.*, 2002; Meyer, 2010; Meyer and González-Gómez, 2018a).

While the most common molecular profile of both human and mouse CR cells has been defined by co-expression of RELN and TBR1 (Hevner *et al.*, 2003; Meyer and González-Gómez, 2018a; Elorriaga, Pierani and Causeret, 2023), these cannot be considered exclusive markers, as RELN can also be expressed by other interneurons (Alcántara *et al.*, 1998; Pesold *et al.*, 1998; Elorriaga, Pierani and Causeret, 2023) and TBR1 is expressed by pallial neurons, including other cortical subtypes such as layer VI neurons (Hevner *et al.*, 2001). Therefore, a combination of additional markers would be necessary to identify this heterogeneous population. Based on immunohistochemistry (IHC) analysis of human fetal tissue at different stages of development (CS16-GW23), additional markers such as TP73 (Meyer *et al.*, 2002), CALB2 (Rio *et al.*, 1995), CXCR4 (Meyer and González-Gómez, 2018b) and ACHE (Meyer and González-Hernández, 1993) have been reported, while for RELN+TBR1+TP73- CR cells, no additional specific positive marker have been described (Elorriaga, Pierani and Causeret, 2023). In human fetal RNAseq datasets, while some studies have annotated CR cells (Nowakowski *et al.*, 2017; Fan *et al.*, 2018, 2020; Ramos *et al.*, 2022; Cameron *et al.*, 2023), in the majority only RELN was used as a marker, thereby leading to potential misidentification. Only Li et al. (2023) used TP73 as a marker in addition to RELN, however TP73 is absent from ventral-pallium-derived CR cells (Moreau *et al.*, 2021), thereby missing this subpopulation.

Due to the limited availability of early human fetal brain samples, neural organoids have emerged as platforms to understand features of human CR cells. Nonetheless, the same limitation as for fetal tissue applies to in vitro models such as unguided cerebral organoids (Kadoshima *et al.*, 2013; Lancaster *et al.*, 2013) or cortical organoids (Qian *et al.*, 2016; Velasco, Paulsen and Arlotta, 2019), where a RELN+ cell population was annotated as CR cells in scRNAseq (Velasco, Paulsen and Arlotta, 2019; Paulsen *et al.*, 2022) and spatial transcriptomics datasets (Uzquiano *et al.*, 2022). In one study (Amin *et al.*, 2025), CR cells in an organoid scRNA-seq dataset were identified by RELN and TP73 markers, however, this combination is subject to the same TP73 caveat described above. Overall, it is clear that CR cells have been identified in the literature using multiple and differing criteria, and a systematic reinterpretation of CR cell populations in existing datasets using a curated selection of markers in these human transcriptomic datasets would be needed.

Here, we combined immunohistochemistry and scRNAseq to define a combinatorial code characterizing the heterogeneous population of bona fide CR cells in an unguided cerebral organoid system. Using these defined criteria, we identified and described the molecular profile of CR heterogeneity. We then used this combinatorial molecular code to systematically asses the transcriptomic similarities of this identified CR population with human cells from fetal brain atlases (Eze *et al.*, 2021; Braun *et al.*, 2022; Li *et al.*, 2023) and with cells generated from different organoid protocols (He *et al.*, 2024).

## Results

### Identification of Cajal-Retzius-like cells in cerebral organoids

In order to identify CR cells, we differentiated human pluripotent stem cells using an unguided cerebral organoid protocol which recapitulates the development of multiple brain regions (**Fig.1A**). To evaluate the presence of a putative CR cell population, we performed IHC for neural and CR markers on the organoids between day 35 and day 56 (**Fig.1B,C,E,F,G,H**). Immunostaining at day 35 showed early cortical plate features, including presence of TBR1+ and CTIP2+ neurons, corresponding to layer VI and V respectively (**Fig.1E**), but a limited MAP2+ neuronal area (**Fig.1C,D**). By day 44, quantification of MAP2+ neuronal area showed a significant increase relative to day 35 (**Fig.1D**), with TBR1+/CTIP2+ deep-layer neurons more broadly distributed across this expanded area **(Fig.1E**), suggesting a more advanced state of cortical plate maturation. Cells expressing RELN, TBR1 and CALB2 were detected across all organoid timepoints examined (days 35–56), consistent with the developmental time window over which this population is generated in vivo, from 5.5 PCW, approximating day 39 post-conception (Meyer and González-Gómez, 2018a) (**Fig.1F,G**). Our identification by IHC of a population of putative CR cells suggested similarities with the locally-produced early transient CR cell population reported in fetal tissue. As day 44 corresponded to a more developed cortical plate, we evaluated that this time point could represent a compromise between capturing early developmental features and the possibility of capturing later CR heterogeneity **(Fig.1H)**, and this time point was therefore chosen for comprehensive characterization at the transcriptional level.

**Figure 1.**
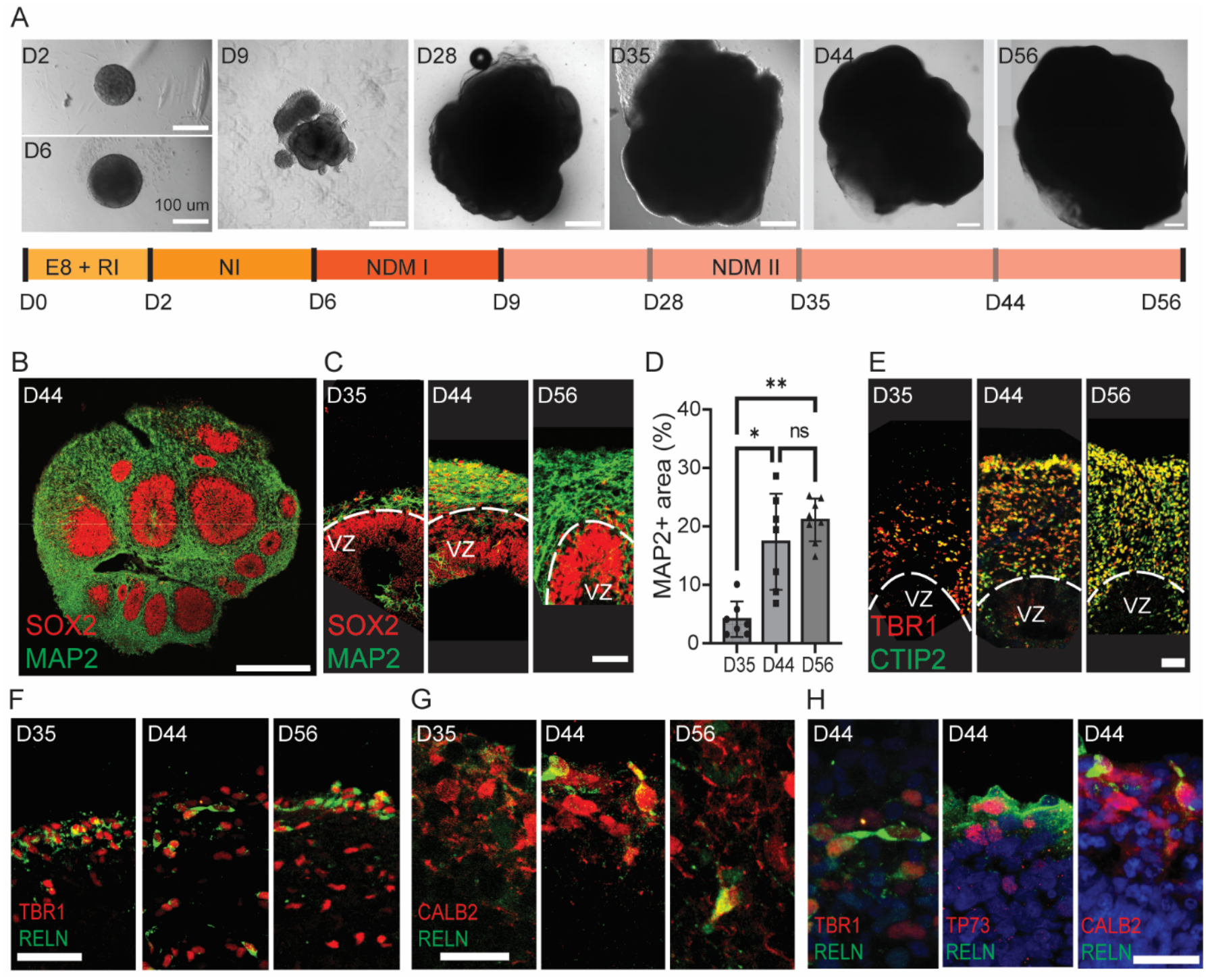
**Immunohistochemical characterization of CR cells in cerebral organoids**. A. Brightfield images of unguided cerebral organoids at day 2, 6, 9, 28, 35, 44 and 56 of culture. (Scale bar: 100 µm) and schematic of differentiation protocol. B. IHC of MAP2+ (green) and SOX2+ (red) in whole organoid at day 44 (Scale bar: 250 µm). C. IHC of MAP2+ (green) and SOX2+ (red) in organoid regions at day 35, day 44 and day 56 (Scale bar: 50 µm). D. Quantification of MAP2/SOX2 area ratio in organoids at day 35, day 44 and day 56. Kruskal-Wallis test followed by Dunn’s multiple comparisons test (D35 n=7 organoids, D44 n=7 organoids, D56 n= 8 organoids). Error bars: standard deviation. E. IHC of CTIP2+ (green) and TBR1+ (red) in organoid regions at day 35, day 44 and day 56 of culture (Scale bar: 50 µm). F. IHC of TBR1+ (red) and RELN+ (green) in organoid regions at day 35, day 44 and day 56 (Scale bar: 50 µm). G. IHC of CALB2+ (red) and RELN+ (green) at day 35, day 44 and day 56 (Scale bar: 25 µm). H. IHC at day 44 of culture with three different combination of markers: RELN (green) and TBR1 (red) (left), RELN (green) and TP73 (red) (center), and RELN (green) and CALB2 (red) (right) (Scale bar: 25 µm). Ventricular zone populated by SOX2+ cells is labelled with VZ and dashed lines indicates the edge of the VZ zone.

Clustering analysis of the scRNAseq dataset revealed multiple neuronal and non-neuronal populations (**Fig.2A-F**) among which a population where RELN and TP73 were among the top 5 differentially expressed genes (**Fig.2B,F, Fig.S1A, Table S1**). Additionally, this population expressed high levels of TBR1 and CALB2, providing evidence that this population could represent bona fide CR cells (**Fig.2B,C,D,F**). To further confirm the identity of the CR cell candidate population, we verified the absence of FOXG1 expression (**Fig.2E,F**) in this cell population. Collectively, these findings support the presence of a bona-fide CR cell population in our organoids, and define a set of markers for further CR characterization.

**Figure 2.**
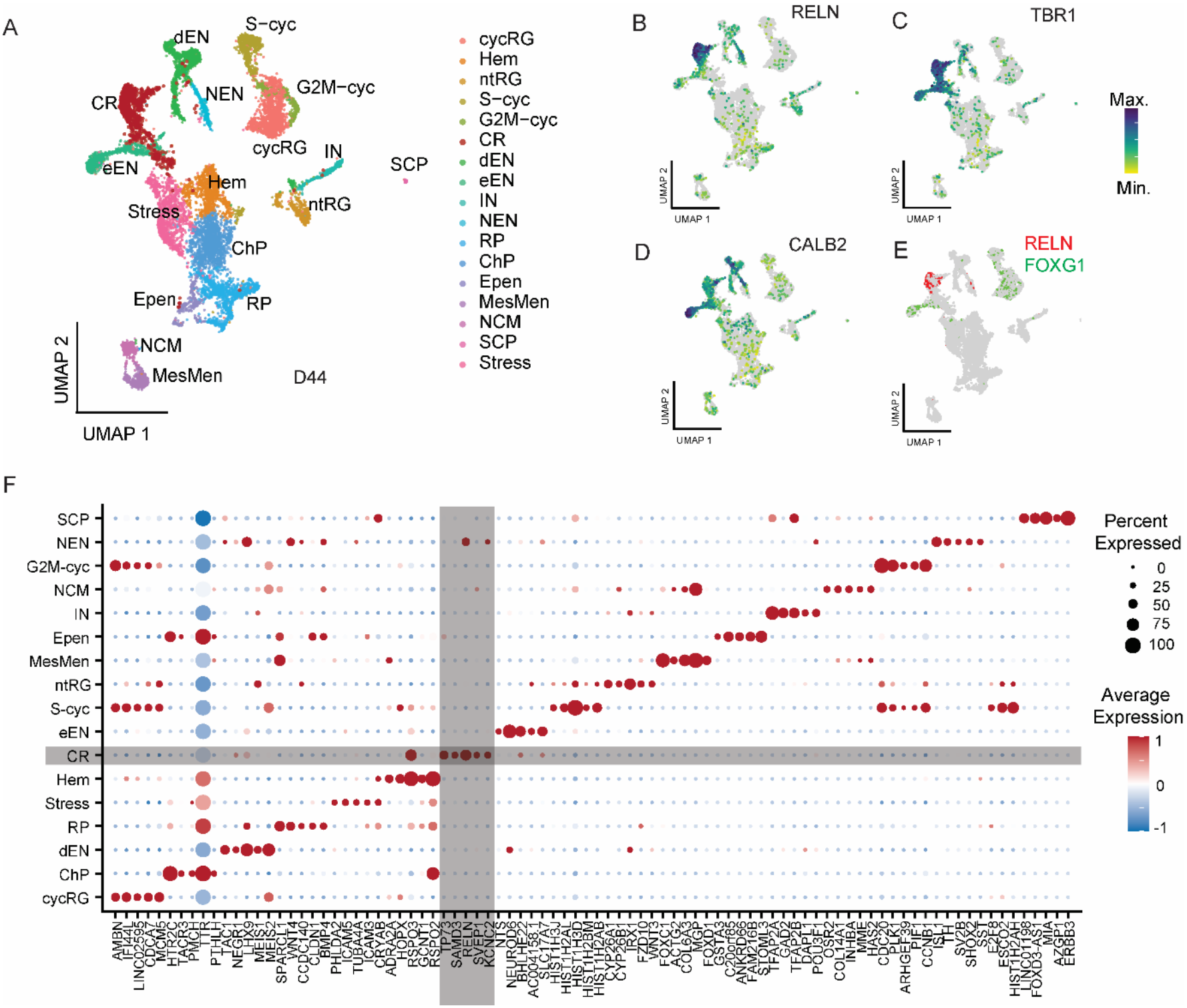
Transcriptomic identification of CR cells in cerebral organoids. A. UMAP of organoid annotated cell populations, with CR population labeled in dark red. B-D. Expression of RELN (B), TBR1 (C) and CALB2 (D) within this UMAP. Color intensity reflects normalized expression level (blue=high, yellow=low). E. Expression of RELN (red), FOXG1 (green) and co-expression (yellow). F. Dot plot of top 5 differentially expressed genes (DEG) for each cluster in cerebral organoids. Abbreviations: cycRG (cycling Radial Glia), Hem (cortical hem), ntRG (non-telencephalic Radial Glia), S-cyc (Interphase cycling cells), G2M-cyc (G2M cycling cells), CR (Cajal Retzius cells), dEN (dorsal Excitatory Neurons), eEN (early Excitatory Neurons), IN (inhibitory neurons), NEN (Neuroendocrine neurons), RP (roof plate cells), ChP (choroid plexus), Epen (ependymal cells), MesMen (mesenchymal meningeal cells), NCM (Neural Crest Mesenchymal), SCP (Schwann Cell Progenitor), Stress (stressed cells).

### Deciphering cellular heterogeneity within the CR cell population

In order to evaluate whether the identified CR cluster displayed heterogeneity, we subset this cluster for further analysis. Subclustering revealed four subpopulations (**Fig.3A, Table S2**) that could be initially divided into two groups based on their developmental state. A first subpopulation had high expression of EOMES, NEUROG2, RSPO2, RSPO3, SOX2, and VIM, corresponding to an immature or progenitor-like CR state (**Fig.3B,H**), which we therefore labelled “Immature CR” (IM). The remaining three clusters had higher expression of neuronal markers such as TUBB3 and ELAVL3 (**Fig.3B**), indicating a more mature differentiated state. All three subpopulations expressed to varying levels the canonical gene CR markers RELN, TBR1, CALB2 and TP73, and relatively low FOXG1 (**Fig.3B**). Additionally, these cells expressed the pan-CR identity genes NHLH2, LHX5, and NR2F2 reported in mouse (**Fig.3B**). Within the three differentiated CR subpopulations, we sought to determine the molecular basis for further classification of heterogeneity. One of the subclusters, which we annotated as “T-”, presented low TP73 expression and high expression of MEIS2 and CALB2 (**Fig.3B,F,I**), an expression profile similar to ventral pallium-derived CR cells in mouse (Moreau *et al.*, 2021). The other two CR subpopulations expressed higher levels of TP73, suggesting a medial CR subtype. These two subpopulations differed in the expression of NFIX+ (TN) and PBX3+ (TP), corresponding in mouse (Moreau *et al.*, 2021) to medial CR cells originating from hem for the NFIX+ cells and from thalamic eminence/septum for PBX3+ cells (**Fig.3B,J,K**). All TP73+ subtypes presented high expression of medial CR markers such as TP73,LHX1, EBF3 and CDKN1A (**Fig.3B**), while the other subcluster (T-) presented differentially expressed genes including RALYL, GRIA2, NRP2 and SYT4 (**Fig.3B**).

**Figure 3.**
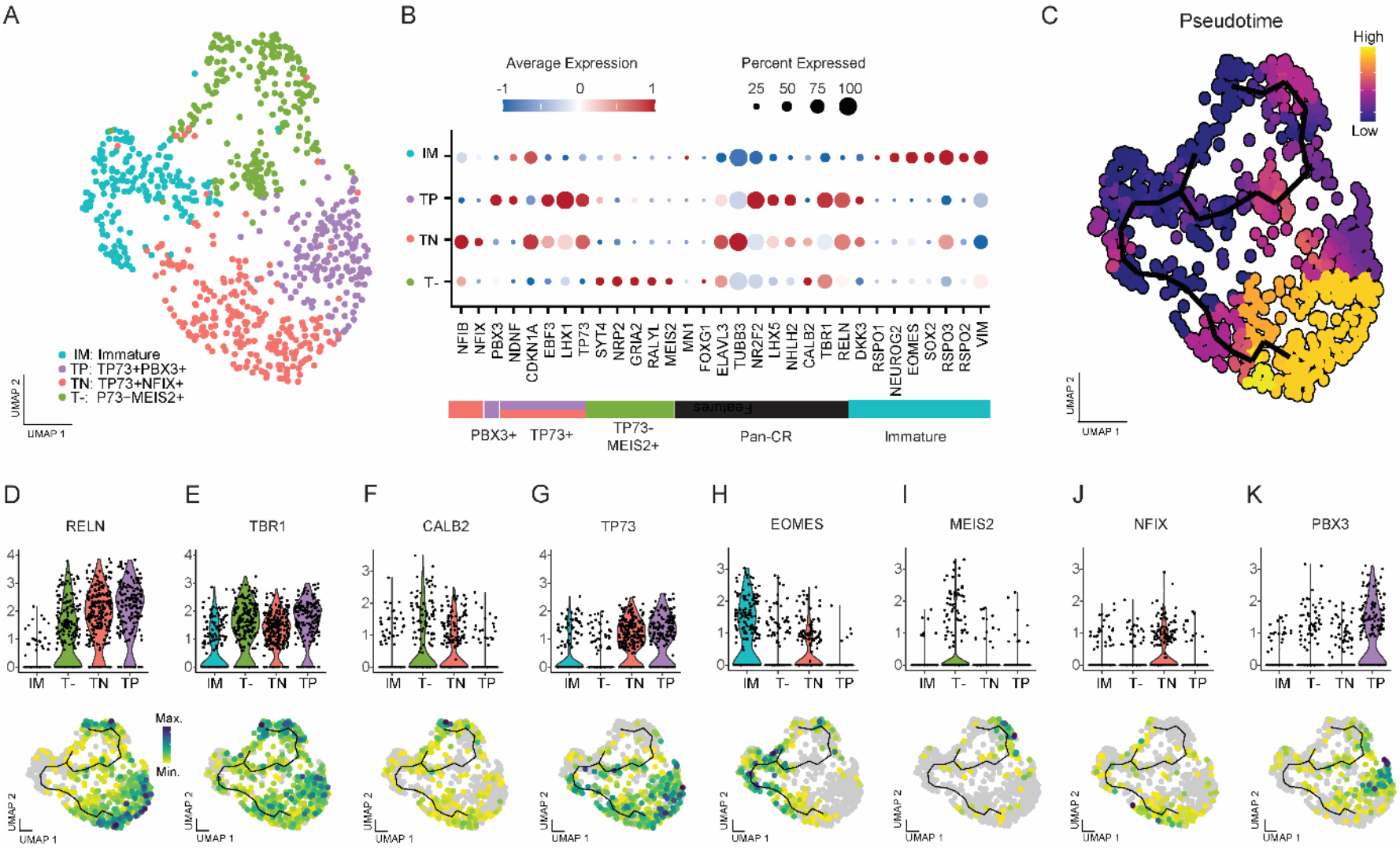
Characterization of CR population heterogeneity. A. UMAP of CR subpopulations from organoid CR population. CR population is characterized by Immature CR (184 cells, 22.4%, labeled in blue), TP73−MEIS2+ CR (225 cells, 27.3%, labeled in green), TP73+PBX3+ CR (174 cells, 21.1%, labeled in purple) and TP73+NFIX+ CR (240 cells, 29.2%, labeled in pink). B. Dot plot with markers for immature CR (blue label), pan CR (black label), TP73−MEIS2+ CR (green label), TP73+PBX3+ CR (purple label), TP73+NFIX+ CR (pink label). C. UMAP with pseudotime plot of CR subpopulations. D-K. Violin plot (top) and UMAP (bottom) of RELN (D), TBR1 (E), CALB2 (F), TP73 (G), EOMES (H), MEIS2 (I), NFIX (J) and PBX3 (K) expression in CR subpopulations.

To understand the lineage relations between the identified CR subpopulations, we performed trajectory inference using Monocle3 (**Fig.3C**). Using the immature CR population as the manually defined root, we found that the trajectory bifurcated into two branches, corresponding to the presence and absence of TP73 expression in the mature CR clusters (**Fig.3G).** Both branches of the mature CR populations exhibited comparable levels of CR markers (RELN, TBR1) and general neuronal maturation markers (STMN2, TUBB3) (**Fig.3B,E,F, Fig. S1B,C**) suggesting that neither cluster represented an intermediate state of the other.The TN cluster had the highest pseudotime value, suggesting that this subpopulation represented the most differentiated CR cell subtype.

### Independent human organoid datasets capture transcriptionally similar CR populations

We next asked whether CR cells were represented in previously published neural organoid datasets. We used the reference Human Neural Organoid Cell Atlas (HNOCA) (He *et al.*, 2024) to identify putative CR cells. No CR population is included in the HNOCA’s harmonized cell-type annotation (**Fig.4A**). Some contributing datasets retain original, study-level annotations that label a subset of cells as CR based on RELN expression. However, RELN expression alone is insufficient to establish CR identity. We therefore identified de novo a candidate CR population within the HNOCA’s harmonized annotation, applying our established marker criteria: co-expression of RELN, TBR1, CALB2 and TP73, together with absent or low FOXG1 expression. This identification was performed using a combination of three approaches: pseudobulk Spearman correlation, Harmony-corrected joint embedding with neighbor enrichment analysis, and anchor-based label transfer.

**Figure 4.**
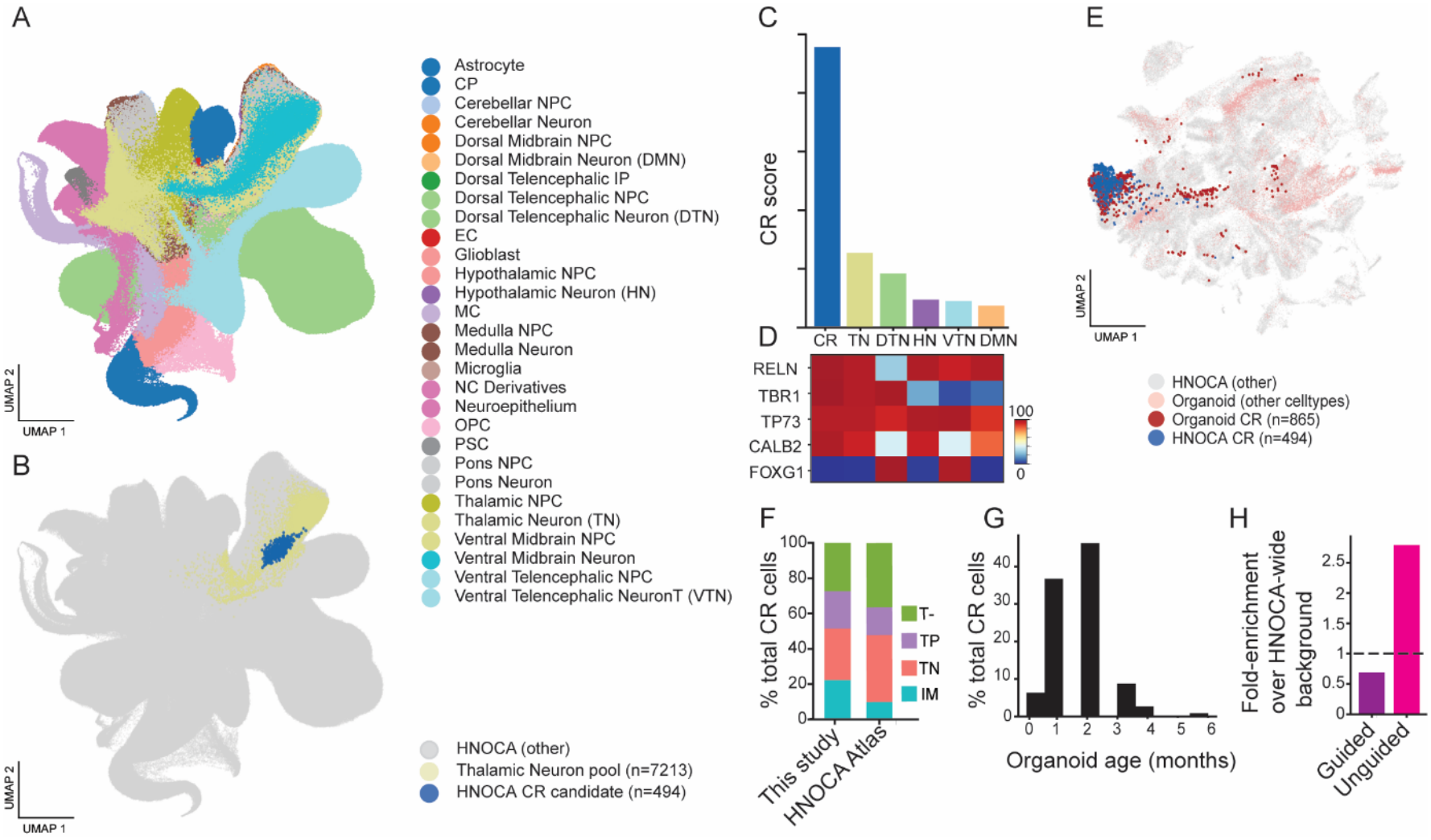
**Identification of CR cell population in HNOCA (Human Neural Organoid Cell Atlas)**. A. UMAP of HNOCA annotated populations. B. UMAP of HNOCA with Thalamic Neurons (light yellow) and HNOCA CR candidate (blue) highlighted. C. Quantification of 6 clusters having highest CR score (RELN/TBR1/CALB2/TP73), with CR candidate cluster highlighted in blue and Thalamic Neuron in light yellow. D. Heatmap of ranking for DEGs of CR markers (RELN/TBR1/CALB2/TP73) and FOXG1. Y axis comprise the 5 genes (RELN/TBR1/CALB2/TP73/FOXG1) and the X axis comprise the top 6 HNOCA clusters evaluated. E. Harmony joint-embedded UMAP of HNOCA and organoid datasets, HNOCA cell highlighted in grey, organoid cells highlighted in light red, HNOCA CR candidate highlighted in blue and CR organoid cells highlighted in dark red. F. CR subtype proportions found in this study based on annotated subtypes compared to HNOCA atlas, assigned via PCA-projection kNN label transfer (Immature CR in blue, TP73+NFIX+ in pink, TP73+PBX3+ in purple and TP73- in green). G. Distribution of HNOCA CR population over organoid age in months. H. Distribution of HNOCA CR cells in guided vs. unguided organoid types, represented as fold-enrichment over HNOCA-wide background.

Using already established clusters in the HNOCA dataset (**Fig.4A**), we found based on the criteria detailed above a putative CR population embedded within the HNOCA “Thalamic Neuron” cluster **(Fig.4B).** The organoid CR cluster’s average gene expression profile correlated most strongly with this HNOCA putative CR candidate population (Spearman correlation ρ = 0.891) and, closely, with its parent Thalamic Neuron category (ρ = 0.888) **(Fig.S2A, Table S3).** Notably, this putative CR population did not express thalamic neuron marker genes (GBX2/OTX2/TCF7L2/LHX9/SHOX2) **(Fig.S2B),** indicating that the CR population in this dataset was a nested population within the cluster labeled as thalamic neurons. The transcriptomic profile of several neuronal HNOCA clusters presented high correlation with our organoid CR population **(Fig.S2A).** We therefore applied targeted marker exploration to resolve CR cell identity between these clusters. First, HNOCA CR candidate population scored highest, compared to the rest of HNOCA clusters, for combined RELN/TBR1/CALB2/TP73 expression (2.30, compared to 0.60 for the second-ranked cluster) **(Fig.4C, Table S4).** Second, these four markers ranked highest among the differentially expressed genes, while FOXG1 ranked near the bottom, together supporting CR identity for this population **(Fig.4D, Table S5).**

HNOCA CR cluster similarity to organoid CR cells was further supported by Harmony-corrected joint embedding and anchor-based label transfer. First, the organoid CR cluster and the candidate HNOCA population showed substantial overlap in the joint-embedded UMAP (**Fig.4E**). Quantification of the nearest neighbors of the organoid CR population confirmed preferential mixing with the candidate HNOCA CR population (2.48-fold enrichment over a permutation-based null distribution restricted to the thalamic neuron pool, p < 0.00001, n-permutations=100,000, k=30) (**Fig.S2C, Table S6 & S7**), supporting a shared transcriptional profile between the two populations. Second, when projected onto the organoid reference UMAP via anchor-based label transfer, HNOCA CR cells localized preferentially within the organoid CR cluster, rather than with any other organoid cluster, supporting a close transcriptional affinity between the two populations **(Fig.S2D).** Having established a genuine CR population in the HNOCA dataset, we next asked whether the subtype heterogeneity observed in the organoid CR cells was also present in this population. Projecting organoid CR subtype signatures onto HNOCA CR cells (PCA-projection kNN label transfer) identified TP73-CR (36.3%), TP73+NFIX+ CR (37.9%), TP73+PBX3+ CR (15.8%) and Immature CR (9.9%) subtypes, at proportions relatively similar to those in our original organoid population **(Fig. 4F, Table S8).**

We then asked whether the CR population preferentially mapped to a specific organoid age window. We identified that the HNOCA CR population was composed mainly of cells from organoids aged 1 to 2 months (**Fig.4G**), a time window corresponding to the peak of in vivo CR cell production around CS22/23 (approximately PCW 8) (Meyer and González-Gómez, 2018a). Because the HNOCA dataset comprised both guided and unguided organoid differentiation protocols, we next thought to determine whether CR cells were differentially represented within these two organoids types. Interestingly, a substantial fraction of the candidate CR cells derived from datasets generated following unguided differentiation protocols (40.9%), representing a marked overrepresentation relative to their prevalence across the atlas as a whole (14.7%; 2.8-fold enrichment, p = 1.88 × 10⁻⁴⁵) **(Fig.4H).** This pattern is consistent with unguided protocols generating a broader range of brain regions in the organoid, which may better capture the extracortical CR progenitor niches than more restricted guided protocols.

### Mapping Cajal-Retzius cell population to human fetal brain atlases

We next sought to assess whether the CR cell population identified in organoids corresponded to a comparable population of the in-vivo developing human brain. To this end, we used three independent human fetal brain datasets (hereafter referred to as Li, Braun, and Eze) spanning a combined developmental window between PCW 4 to PCW 21 and differing in the brain regions sampled (age and regional scope detailed in **Table S9**).

We first analyzed the dataset from Li, comprising 33 human fetal samples (Li *et al.*, 2023) which annotated one cluster (Cluster 15) as CR cells based on high expression of RELN and TP73 **(Fig.5A).** While this annotation refines the identity of putative CR beyond RELN expression alone, TP73 is not expressed in all CR subtypes. Our analysis, using the same pipeline as applied to the HNOCA dataset, supported Cluster 15 as a CR population. Consistent with CR identity, Cluster 15 presented by far the highest RELN/TBR1/CALB2/TP73 module score among Li clusters (approximately 10-fold higher than the second-ranked cluster) **(Fig.5B, Table S10).** Additionally, Cluster 15 was the only cluster in this dataset in which RELN, TBR1, CALB2 and TP73 all ranked high for DEGs, while FOXG1 ranked near the bottom **(Fig.5C, Table S11).** The organoid and Cluster 15 CR populations showed strong transcriptional similarity, supported by three independent analyses: correlation, joint embedding, and label transfer. First, correlation analysis showed that average gene expression was strongly correlated between Cluster 15 and the organoid CR cluster (Spearman ρ= 0.909), the highest correlation of any cluster in the Li dataset **(Fig.S3A, Table S12).** Second, in a Harmony-corrected joint embedding, the organoid and Cluster 15 CR populations occupied the same region of transcriptional space (**Fig.S3B**). Neighbor enrichment analysis confirmed this overlap, with fetal CR cells enriched approximately 116-fold above the null-permuted nearest neighbors of organoid CR cells (permutation test, p<0.0001, n=10,000, k=30) (**Fig.S3C, Table S13**). Third, when projected into the organoid reference UMAP via anchor-based label transfer, Cluster 15 cells localized preferentially within the organoid CR cluster region, further supporting organoid CR cells as the closest transcriptional match to this fetal population (**Fig.5D**)

**Figure 5.**
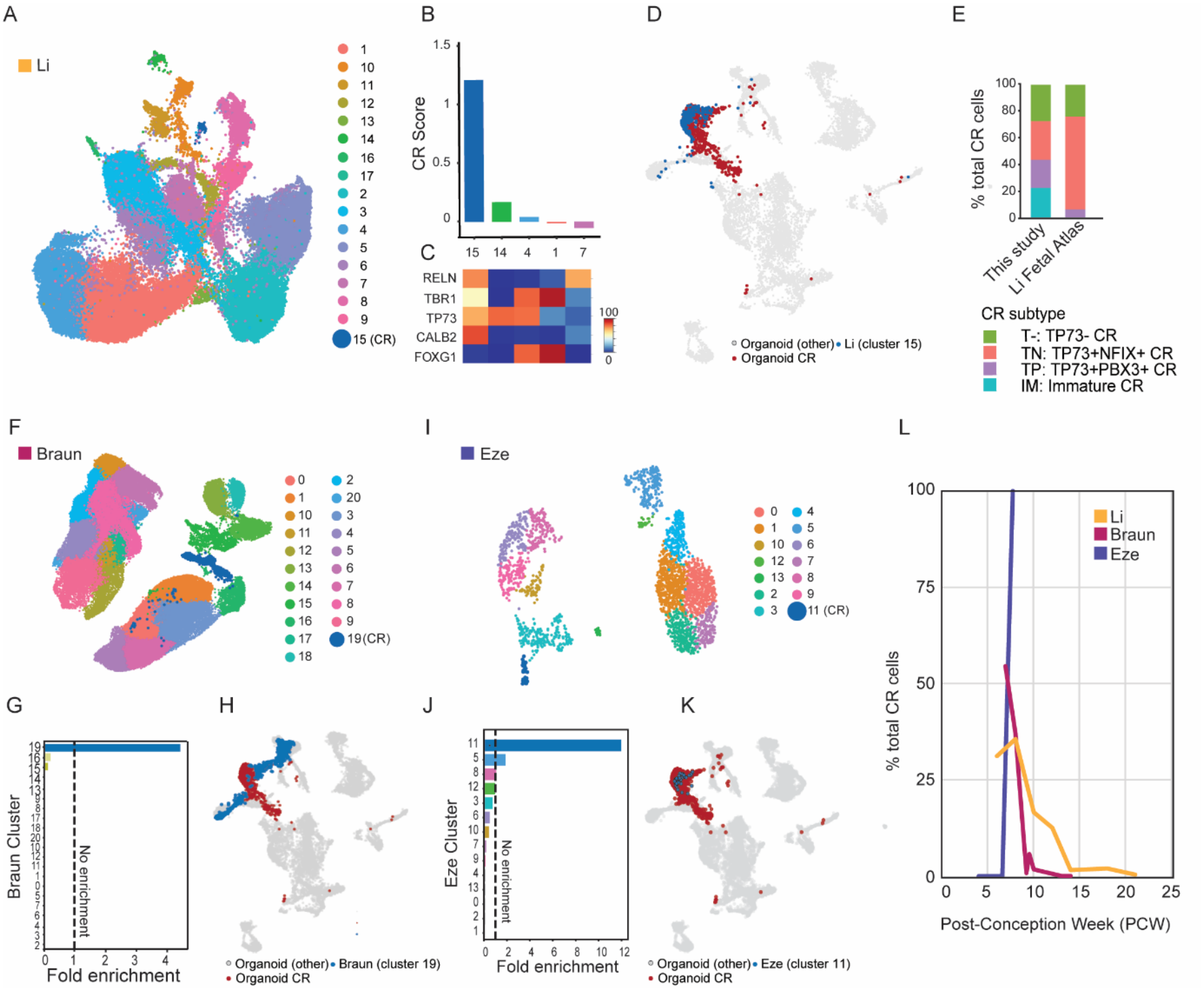
CR populations in three human fetal atlases. A. UMAP of Li dataset from glutamatergic neurons, with candidate CR population (cluster 15) labeled in blue. B. CR score for 5 clusters with highest CR score, with cluster 15 labeled in blue. C. Heatmap of DEG ranking in for CR markers. D. UMAP of organoid dataset with CR population highlighted in dark red and Li (cluster 15) CR population projected labeled in blue via PCA-projection label transfer. E. CR subtype proportions found in this study (based on the organoid’s own annotated subtypes) and Li atlas. F. UMAP of Braun populations, with CR cluster 19 labeled in blue. G. Quantification of organoid CR neighbor enrichment (k=30) with Braun clusters (4.42-fold-enrichment over permutation null, p = 0.0001, n=10,000 permutations) Dashed line at fold-enrichment value of 1. H. UMAP of organoid dataset with CR population highlighted in dark red and Braun CR cluster 19 labeled in blue and projected via PCA-projection kNN label transfer. I. UMAP of Eze populations, cluster 11 labeled in blue. J. Quantification of organoid CR neighbor enrichment (k=30) with Eze clusters (21.84-fold-enrichment over permutation null, p = 0.0001, n=10,000 permutations). K. UMAP of organoid dataset with CR population highlighted in dark red and Eze CR cluster 11 labeled in blue projected via PCA-projection kNN label transfer. L. Percentage of cells per dataset in different ages in PCW.

Having established Cluster 15 as the CR population, we next asked whether the subtype heterogeneity observed in the organoid CR cells was also present in vivo. Projecting organoid CR subtype signatures onto Li fetal CR cells (PCA-projection kNN label transfer) identified T-(25.1%), TN (67.2%), and TP CR (7.7%) subtypes, while no Immature CR cells were detected (**Fig.5E, Table S14**). Consistent with CR cell’s known early and transient identity, more than 60% of Li CR cells derived from samples aged PCW 6 to 8 (**Fig.5L**).

The Li dataset’s coverage was limited to brain regions including neocortex, diencephalon, midbrain and cerebellum. Therefore, to test whether this correspondence held independently of regional sampling, we next examined the Braun et al. (2023) atlas, which spans a comparable developmental window as the Li dataset from 26 individuals but resolves finer-grained sub-regional specification (**Table S9**). Because the Braun fetal atlas lacked an annotated CR cell population, we used two independent approaches to identify a candidate CR population from the 20 clusters obtained by reclustering telencephalic cortical neurons **(Fig.5F).** First, we used whole-transcriptome correlation to identify Cluster 19 as the strongest match to the organoid CR cluster (Spearman ρ=0.64) **(Fig.S3D, Table S15).** Second, because whole-transcriptome correlation reflects a cluster’s complete transcriptional profile rather than CR-specific identity, we computed a targeted CR score based on RELN, TBR1, TP73, and CALB2 expression, combined with DEG ranking of those genes and FOXG1 absence, across all 20 clusters. Five clusters scored positive for potential CR identity (**Fig.S3E, Table S16**). Further analysis showed that all but cluster 19 could be conclusively eliminated as CR clusters based on lack of correlation to either RELN, TBR1, or FOXG1 (**Fig. S3F, Table S17**). Cluster 19’s strong transcriptional similarity to organoid CR cells was further supported by three lines of evidence: its whole-transcriptome correlation (Spearman, ρ=0.64, reported above), a Harmony-corrected joint embedding, and anchor-based label transfer. In this embedding, the organoid and Cluster 19 populations occupied a shared region of transcriptional space **(Fig.S3G)**, with Cluster 19’s cells enriched 4.42-fold relative to the permuted null distribution among nearest neighbors of organoid CR cells (permutation test, p<0.0001, n=10,000, k=30), (**Fig.5G**, **Table S18**). Additionally, when Cluster 19 cells were projected into the organoid reference UMAP via anchor-based label transfer, they localized preferentially within the organoid CR cluster region, further supporting organoid CR cells as the closest transcriptional match to this fetal population (**Fig.5H**). Having established with independent methods that the identified Braun population represented CR cells, we sought to identify whether the CR subtype heterogeneity observed in organoid CR cells was also present in this population. However, CR population heterogeneity could not be resolved in this dataset since one of the key genes distinguishing CR subtype identities, TP73, was poorly captured in the Braun dataset. The low expression of TP73 suggests a potential technical artifact of the dataset rather than a biological absence of TP73+ CR cells, as TP73 was normally expressed in the Li dataset, but depleted across the entire Braun dataset, not only within the CR cluster (**Fig.S3H, Table S19**). As in the Li dataset, cells comprising the Braun CR population concentrated at PCW 6.9 to 8.0 PCW, corresponding to early timepoints of cortical development and consistent with the timing of CR cell emergence reported in in vivo IHC studies of fetal tissue (Meyer and González-Gómez, 2018a) (**Fig.5L**).

Given the concentration of fetal CR cells at early timepoints in the Li and Braun datasets, we next examined the Eze atlas (Eze *et al.*, 2021) which samples an earlier and narrower developmental window than previous datasets (CS 12-22), from ten individuals (**Table S9**). Applying the same criteria as with Braun and Li datasets, we identified Cluster 11 as a putative CR population in the Eze dataset (**Fig.5I**). This population showed the highest Spearman correlation to the organoid CR population among all Eze clusters (ρ =0.76) **Fig.S3I, Table S20).** Targeted marker analysis further supported this identification, with Cluster 11 scoring highest for combined RELN/TBR1/CALB2/TP73 expression (0.85, compared to 0.45 for the second-ranked cluster) (**Fig.S3J, Table S21**) and was the only cluster in which all four markers ranked high in the DEGs while FOXG1 ranked near the bottom (**Fig.S3K, Table S22**). Cluster 11’s similarity to organoid CR cells was further supported by Harmony-corrected joint embedding and anchor-based label transfer. First, cluster 11 cells were aggregated in the same transcriptional area as the organoid CR cells (**Fig.S3L),** with a 21.84-fold enrichment over the null-permuted mean (permutation test, p<0.0001, n = 10,000, k=30) of Cluster 11 cells among the nearest neighbors of organoid CR cells (**Fig.5J**, **Table S23**). Second, when Cluster 11 cells were projected onto the organoid reference UMAP via anchor-based label transfer, they localized preferentially in the same region of the organoid CR cluster, supporting Cluster 11 as the closest transcriptional match to the organoid CR cells (**Fig.5K).** In this dataset, CR subtypes could not be resolved in Cluster 11, here due to its small size (37 cells) rather than due to any technical artifact. Nonetheless, Cluster 11 cells were concentrated at CS22, equivalent to PCW 7.5, consistent with the early developmental time observed in Li and Braun CR populations (**Fig.5L**). Overall, our systematic analysis approach identified transcriptionally validated CR populations across three independent human fetal brain datasets. More than 60% of identified CR cells across all three datasets derived from samples between PCW 6 to PCW 9, corresponding to early timepoints in development when CR cells are generated, with the proportion of detectable CR cells declining with increasing developmental age.

## Discussion

CR cells have been characterized transcriptionally in mouse, but limited human fetal tissue has challenged analysis of this important cell population in the human. In this study, we sought to define the molecular hallmarks of human CR cells and to determine if they could be identified using these criteria in human cerebral organoids and fetal brain tissue. We first identified this population in human cerebral organoids by immunohistochemistry using previously reported markers. In order to more comprehensively characterize these cells transcriptomically, we selected a panel of combinatorial markers (RELN+/TBR1+/CALB2+/TP73+/FOXG1-) and developed an analysis pipeline to unambiguously defined CR cells in human organoid and fetal tissue datasets. We also resolved CR population heterogeneity by further subsetting of this population, and identified an immature CR state and three mature CR subtypes.

Our systematic characterization of CR cells was underpinned by a curated selection of markers and a systematic analysis strategy. This approach contrasts with other organoid and fetal atlas studies where CR cells were labelled based on limited or incomplete marker selection. For example, previous studies in human fetal cells (Li *et al.*, 2023) and organoids (Amin *et al.*, 2025) identified CR cells by the combination of RELN and TP73, a set of markers which may also identify non-CR cells or miss a critical TP73- CR subpopulation. In our organoid dataset, we present the CR population using the full marker set described from mouse, in addition to the four CR main markers and the absence of FOXG1, providing the first detailed characterization of the CR population in human tissue in vitro, making possible the first direct comparison against previously reported mouse data.

In this study we also explored CR transcriptional heterogeneity in humans, defining subtypes through a combinatorial marker code. First, we identified and characterized the immature CR state in human samples, which had only previously been described in mouse cortex (Loo *et al.*, 2019). Three distinct mature transcriptional CR subtypes were also identified in our sample. Two of the CR subpopulations expressed TP73, LHX1 and EBF3 genes, and these two subtypes differed in the expression of PBX3 and NFIX genes, which are associated with different niche of origins in mouse, with PBX3+ of thalamic and septum origin, and NFIX/NFIB+ with cortical hem origin. As in this study, a TP73-MEIS2+ CR subtype was previously identified (Moreau *et al.*, 2021), and has been associated to TP73- CR cells originating from the ventral pallium, but this CR cell niche has not been described in humans (Meyer and González-Gómez, 2018a). Overall, our subtype analysis demonstrates that CR cells are not homogeneous, but rather contain subtypes suggestive of different niches of origin, and may be more similar between mouse and human than previously thought. To further explore whether these CR subpopulations in humans originate from similar niche progenitors as in mouse, human cerebral organoids such as the one used here could be used in lineage tracing experiments and at earlier time points for further progenitor niches characterization.

The CR cells we identified in our organoid dataset were also identified across sequencing atlases from a large pool of neural organoids (HNOCA) and three fetal brain atlases (Li, Braun & Eze), suggesting that our combinatorial marker selection rules are broadly applicable. We determined that within the broader HNOCA organoid dataset, combining both guided and unguided organoids, CR cells were generated at significantly higher proportion in unguided protocols, likely because CR cells originate in extracortical niches that are not modelled in more targeted brain-specific regions in guided cortical protocols. Additionally, we found that most HNOCA CR cells were identified in early organoid between 1 and 2 months of differentiation, consistent with CR cells’ role as an early and transient population. We also identified CR populations in three independent fetal tissue datasets, with all of them presenting the highest proportion of CR cells at early PCW 7-8, consistent with our findings in organoids. This study therefore provides the first identification of a CR population across independent human fetal datasets using a combination of markers, rather than the narrower criteria used in previous studies.

Across organoid and fetal tissue datasets, we also further defined heterogenous subpopulations within the identified main CR populations. In HNOCA, cells resembling the four subpopulations identified in our dataset were present at relatively similar proportions as in our own organoid dataset, highlighting that CR heterogeneity is a conserved feature in multiple organoid differentiation protocols. Additionally, CR heterogeneity was also explored in the fetal atlases, where CR subpopulations were clearly resolved in one dataset (Li). Conversely, it was not possible to faithfully assign subtypes to the cells in the Braun atlas due to a platform-specific technical artifact and in the Eze dataset due limited sample size. Additionally, while the Li CR population was composed of the three mature CR subtypes, we could not identify the immature CR state. This limitation could be due bioinformatically to the immature CR population being assigned to a group of cells different from the main CR population, or biologically to the fact that immature CR cells are more transient or spatially localized in fetal tissue and were not captured in current fetal datasets, or, finally because this immature state is a transitional cell state artefact of organoid culture.

Taken together, the results of this study demonstrate the presence of bona fide Cajal Retzius cells in unguided cerebral organoids. By combining IHC and scRNAseq analysis, we reveal uncharacterized heterogeneity of human CR subpopulations only previously observed in mouse, describe an immature CR state for the first time in humans. We also provide three orthogonal methodologies which validate the transcriptional similarities between this organoid population and fetal and organoid atlases. This characterization provides the first extensive transcriptomic characterization of this cell population in humans. Our results support the use of organoid systems as models to study human-specifics features of this heterogeneous population. Nonetheless, we also highlight important limitations of these model systems, such as the lack of layered cortical cytoarchitecture, which makes the identification of CR cells by location and the study of migration patterns of these cells challenging. Additionally, a longitudinal characterization of cerebral organoids would be required to understand the time of onset and programmed cell death in unguided cerebral organoids. Together, these findings provide new insight into this population that shapes key aspects of cortical development, and establish a foundation for future studies of this population in human brain evolution and neurodevelopmental disorders

## Materials and Methods

### hiPSC culture and maintenance

hiPSC cells (Sigma WT, IPSC0028) were cultured in Matrigel (Corning, 3516) coated 6-well plates (VWR, 3516) and were feeded with E8 Flex medium (Thermo Scientific, A2858501). Cells were split with pre-warmed Dispase (Sigma, D4693) when hiPSC colonies reached 70-80% confluency.

### Unguided cerebral (whole-brain) organoid formation and maturation

Organoids were generated based on a previously described protocol (Lancaster and Knoblich, 2014) with modifications reported in (Salmon *et al.*, 2022): shortened embryoid body (EB) formation to 2 days, shortened neural induction period to 4 days, and time in neural differentiation medium without vitamin A (NDM w/o vit. A) shortened to 4 days. At day 0, cells were washed with 1 mL of PBS (Gibco, 1001015) after which prewarmed Accutase (Gibco, A1110501) was added for 10 mins at 37°C. After, 1 mL of DMEM F12 with HEPES (Gibco, 31330038) was added and single cells were collected in a 2 mL collection tube (Santa Cruz Biotechnology, SC-200270). Cells were counted using a Neubauer counting chamber (Sigma Aldrich, BR717810) and were centrifuged at 300 rcf, 5 mins. After the end of centrifugation, supernatant was removed and the cell pellet was resuspended in 1 mL E8 medium containing 10µM Rock Inhibitor (RI) (HelloBio, HB2297). EBs were formed with 9.000 hiPSC cells per 96-well (Falcon, 351177) and kept in E8 flex medium + RI (10 µM) for 48 hours. EB were then cultured in Neural Induction (NI) medium for 4 days, being NI medium composed of DMEM-F12 with 1% (vol/vol) N2 supplement (Invitrogen, 17502048), 1% (vol/vol) GlutaMAX supplement (Invitrogen, 35050-038), 1% (vol/vol) MEM-NEAA (Sigma, M7145) and Heparin (final concentration: 1 µg/ml, Sigma, H3149). At day 6, brain organoids were embedded Growth factor reduced (GFR) Matrigel (Becton Dickinson, 354230). For Matrigel embedding, modified embedding described in Salmon et al. 2022 was followed. Briefly, 10 EBs were transferred onto a Parafilm square (Sigma, P7793-1EA), and media from the organoids was removed. 20 ul of Matrigel was added, the square film was turned upside down and kept in the incubator for 15 mins. Afterwards, additional 10 µL of Matrigel was added on top of the organoid and allowed to polymerize in the incubator for another 5 mins. Afterwards, the Matrigel drop was gently moved with medium flowing from the Parafilm square to pre-treated anti-adherent 6 well plate (VWR, 3516). Each well contained 4 to 5 organoids in 3 mL of Neural Differentiation Medium (NDM) w/o vit. A each well. NDM composition being 1:1 DMEM-F12 and Neurobasal, 0.5% N2 supplement, 0.025% Insulin (Sigma, I9278-5ML), 1% GlutaMAX supplement, 0.5% MEM-NEAA, 1% penicillin-streptomycin, 1% B27 supplement (Invitrogen, 12587010) and 0.035% 2-mercaptoethanol (Merck, 8057400005). After gel embedding, organoids were cultured in suspension in NDM w/o vit. A for 3 days in a 6-well plate. From day 9, brain organoids were cultured in NDM with vitamin A (NDM vit. A) until the termination of the experiment at day 35, day 44 or day 56. Medium was changed every 2 days. NDM vit. A shared the same composition as NDM except for B27 supplement enriched with vit. A. (1:200)

### Cerebral organoid fixation and cryosection

Cerebral organoids were fixed at day 35, day 44 and day 56. Organoids were washed with PBS and a 4% PFA solution (Sigma-Aldrich, 158127-500G) was added and kept overnight at 4°C. PFA was removed and organoids were washed with PBS 3 times for 10 minutes. Organoids were allowed to sink in a 30% sucrose (Acros Organics, 220900010) solution overnight (ON). Organoids were then embedded in OCT (Thermo APD Consumables, 6502), cryosectioned in 20 µm slices using a Leica cryotome (Leica microsystems, Leica CM 1900) on Super Frost Plus adhesion glass slides (Fisher Scientific, 15438060).

### Immunohistochemistry (IHC)

Sections were blocked and permeabilized in PBS based blocking solution: 0.3% Triton X-100 (PanREAC AppliChem, A4975.0500) and 0.5% BSA (Sigma-Aldrich, A497-100G), using 600 µL per slide. Sections were then incubated with primary antibodies dissolved in blocking solution at the following dilutions: CALB2 (Goat, Swant Technologies, CG1, 1:2000), CTIP2 (Rat, Abcam, ab18465, 1:500), MAP2 (Mouse, Merck, MAB3418, 1:200), Reelin (Mouse, MBL, D223-3, 1:300), Reelin (Rabbit, Proteintech, 20689-1-AP,1:300), SOX2 (Goat, R&D Systems, AF2018-SP, 1:500), TBR1 (rabbit, abcam, ab31940, 1:500), TP73 (mouse, Santa Cruz Technologies, sc-17823, 1:300). Samples were then washed 3 times with PBS for 10 minutes. Slices were then incubated with secondary antibodies for 2 hours at RT. Secondary antibodies used were Alexa Fluor 488 Anti-Mouse (Donkey, Life Technologies, A22766, 1:500), Alexa Fluor 555 Anti-Rabbit (Donkey, Life Technologies, A31572, 1:500), Alexa Fluor 647 Anti-Rat (Goat, Life Technologies, A21247, 1:500), Alexa Fluor 647 Anti-Rabbit (Goat, Life Technologies, A21244, 1:500), Alexa Fluor 647 Anti-Goat (Donkey, Life Technologies, A21447, 1:500) and Hoechst (Sigma Aldrich, 14533, 1:1000 & 1:500). Samples were then washed 3 times with PBS for 10 minutes.

### Image acquisition

Bright field images of cerebral organoids were acquired with EVOS M5000 microscope system. IHC images were acquired with Leica SP8 confocal microscope.

### MAP2+ and SOX2+ area quantification

Image analysis was performed using Fiji. ROIs of whole organoid were drawn manually at day 35 (n=7 organoids), day 44 (n=7 organoids) and day 56 (n=8 organoids). MAP2+ and SOX2+ positive areas were obtained via Otsu auto-thresholding (with interactive visual validation) and quantification of MAP2+ area (%), SOX2+ area (%) and MAP2+:SOX2+ ratio was calculated. Kruskal Wallis test, followed by Dunn’s multiple comparison test were run on the samples.

### scRNAseq sample preparation

5 same-batch organoids aged 44 days were aggregated and dissociated with prewarmed TryplE Express Enzyme (Gibco, 12605010) for a maximum of 7 mins. Organoids were gently mechanically dissociated using a P1000 pipette until the organoids was disaggregated homogeneously into single cells. The cell suspension was diluted in DMEM (DMEM:F12 with HEPES (Gibco,31330038)) with 20% FBS (Gibco, 26140079). Cells were centrifuged 300rcf for 4 minutes. Supernatant was discarded and the cell pellet was resuspended in NDM (vit A+) and kept briefly on ice until scRNAseq processing.

### scRNAseq sample preprocessing

scRNAseq was performed using 10X Genomics Chromium Single Cell 3’ Kit, v3 (10X Genomics, Pleasanton, CA, USA). Sample cell count and viability were assessed by LUNA dual fluorescence cell counter (Logos Biosystems), aiming for a targeted cell recovery of 10,000 cells. After cell count and QC, samples were loaded onto the HyDrop Hybrid30 platform. Single-cell RNA-seq libraries were prepared according to manufacturer recommendations (Single-cell 3’ reagent kits v3 user guide; CG00052 Rev B), and library quality was assessed using Qubit (ThermoFisher) and Bioanalyzer (Agilent). Sequencing was performed by BGI Genomics. Data generated from sequencing was demultiplexed and mapped against human genome reference using CellRanger v3.0.2.

### scRNAseq analysis of organoid dataset quality control (QC)

Raw count matrices were converted into SingleCellExperiment (sce) object, and doublets were identified using scDblFinder (threshold found:0.437, 13.9% of doublets called) (McGinnis, Murrow and Gartner, 2019). Then the sce object was transformed into a Seurat object. Quality control thresholds for gene counts (nFeature_RNA) and UMI counts (nCount_RNA) were determined using data-driven density-based estimation, defined as the first local minimum of each metric’s kernel density distribution. Cells with nFeature_RNA (1027,95) or nCount_RNA (2402,78) below these thresholds, nFeature_RNA exceeding 20.000 or mitochondrial gene content exceeding 10% were removed.

### scRNAseq analysis of this study’s organoid dataset

Using Seurat (Satija *et al.*, 2015; Hao *et al.*, 2024), data was normalized, highly variable features were identified, and dimensionality reduction was performed using principal component analysis (PCA). Clustering was conducted using a shared nearest neighbor graph at multiple resolutions, and visualization was performed using UMAP (dimensions used were 1:20). Doublet-enriched clusters were identified and removed (at resolution 0.6), followed by reprocessing of the filtered dataset (with the same settings). Cell-cycle effects were regressed during scaling using canonical S and G2/M gene sets. Next, PCA, neighbor graph construction, and UMAP embedding were performed using the first 30 principal components. FindClusters() was run across a range of resolutions, with selection of 0.5 for downstream analysis. FindAllMarkers() was performed with a minimum percentage expression threshold (min.pct) of 0.25, and a log fold-change threshold of 0.25, and DEGs positive marker genes per clusters were ranked, and top25 were used to manually annotate each of the clusters (**Table S1**). Cluster identities were annotated based on canonical marker expression.

### scRNAseq analysis of subset of CR cells from organoid dataset

The cluster labeled as CR was subset from the original dataset. CR subcluster was processed using Seurat with log-normalization, variable feature selection, scaling, and principal component analysis (PCA), followed by graph-based clustering across multiple resolutions and visualization with UMAP (dimensions used were 1:15). Doublet-enriched clusters were identified using combined metadata (scDblFinder classification and elevated UMI counts) and removed (at resolution 0.3), after which the dataset was reprocessed to refine cluster structure (dimensions used were 1:20). Clustering was performed across multiple resolutions, and a resolution of 0.3 was selected for the rest of the analysis. FindAllMarkers () was run, and top25 ranked positive markers genes (DEGs) per cluster were used to annotate CR subpopulations (**Table S2**). Trajectory inference was performed using Monocle3 (Trapnell *et al.*, 2014; Cao *et al.*, 2019) to reconstruct pseudotime dynamics, defining developmental progression from intermediate progenitors (established as root cells) to mature CR states.

### scRNAseq analysis of HNOCA dataset

First, different metadata column for cell type annotations were examined in order to find an annotation level of cell populations that comprised Cajal Retzius cells in HNOCA (reduced object) (annot_level_3_rev2, 29 categories). However, no annotation was found. Therefore, ModuleScore of CR markers (RELN, TBR1, CALB2, TP73) and position in the ranking of DEGs of the CR markers was run on the HNOCA cluster identifying two candidate big clusters, Thalamic Neuron (top 1) and Dorsal Telencephalic Neuron (top 2) (**Table S24, S25**). Thalamic Neuron cluster was subset and Leiden clustering was performed at resolution 1.0, on HNOCA’s own published X_scpoli reference embedding, independent of the organoid. Leiden clusters DEGs rank was checked (Wilcoxon rank-sum test) to see CR markers (RELN, TBR1, TP73, LHX5, LHX1, NR2F2) (**Table S26**), and ModuleScore using CR marker genes was performed in all clusters (**Table S27**), then one cluster was identified by the higher CR marker gene score, the CR marker genes (RELN, TBR1, TP73 and NR2F2) were ranked in the top DEGs list and whether the cluster presented low or absent FOXG1 expression. To confirm this identification was not circular, a split-half validation was performed: the winning cluster was tested for significant elevation (Mann-Whitney U, composite and per-gene) on a marker panel held out from the top-DEG confirmation step (LHX5, LHX1, EBF2, even though LHX5/LHX1 had contributed to the initial composite CR score) and on a fully independent panel not used at any stage of identification (CALB2, BARHL2, NHLH2), both against the rest of the candidate pool (**Table S28**). The identified cluster (n = 494 cells) was labeled as HNOCA CR candidate cluster. An additional metadata labeling column was added to split the HNOCA CR cluster identified within the Thalamic Neuron cluster. To further check their CR identity and lack of Thalamic identity, Thalamic Neuron gene markers expression (GBX2/OTX2/TCF7L2/LHX9/SHOX2) was checked in the HNOCA CR cluster vs the Thalamic Neuron cluster. Average gene expression was calculated for each cluster in both datasets, and each of the clusters was compared with each other by Spearman correlation (Kanton *et al.*, 2019; Bhaduri *et al.*, 2020), which highlighted the similarity of the previously identified HNOCA CR cluster with the organoid CR cluster (ρ = 0.8936). Embedding of organoid and HNOCA was then performed with integration using Harmony (harmonypy v0.0.10) (Korsunsky *et al.*, 2020). Visualization of datasets projection and overlap in UMAP was performed, and overlap between organoid CR cluster and HNOCA CR cluster was quantified by using neighbor enrichment (k=30) calculation, assessed for statistical significance via a permutation test (fold enrichment vs. pool background = 0.92x; enrichment over the null distribution mean = 2.48x; p<0.0001 at the 10,000-permutation floor) (Palla *et al.*, 2022). Additionally, the Dorsal Telencephalic Neuron cluster which presented the second highest affinity for a CR candidate cluster was also explored similarly as the Thalamic Neuron cluster, however, none of the subclusters fitted the requirements for a CR candidate, specifically, FOXG1 gene expression was not low or absent in the subclusters. For CR subtypes fate assignment, the organoid’s four annotated CR subtypes labels (Immature CR, TP73+NFIX+ CR, TP73+PBX3+ CR, TP73- CR) were transferred onto the HNOCA CR cells via PCA-projection k-nearest-neighbor (kNN) label transfer, following the principle of Seurat’s default PCA project anchor-based approach (Stuart *et al.*, 2019): PCA fit on the organoid reference only (n=30, shared HVGs n=2,000), and candidate cells were projected into that fixed space without refitting. Each candidate cell was assigned the majority subtype among its k=30 nearest reference neighbors, with the winning subtype’s neighbor fraction (of k=30 nearest reference neighbors) reported as a prediction confidence score, analogous to Seurat’s prediction.score.max; cells with a prediction score below 0.5 were flagged as low-confidence.

### scRNAseq analysis of human embryonic brain atlas (Li) dataset

First, the full Li dataset was inspected to find subcluster 15 which was labelled in the paper as a CR population. The clusters annotated as glutamatergic neurons were subset according to the glutamatergic neuron CR identity. The glutamatergic neuron dataset clusters were inspected. DEGs in each cluster were ranked (Wilcoxon rank-sum test) and ModuleScore based on the CR markers RELN, TBR1, TP73 and CALB2 was performed. Clusters were evaluated based on high CR score, low or absent expression of FOXG1, and high rank of DEGs for CR markers (RELN, TBR1, TP73 and CALB2). The top identified cluster was labeled as Li CR candidate cluster (Cluster 15). Average gene expression was then calculated for each cluster in both datasets on the shared set of highly variable genes, computed separately per dataset and intersected. Each cluster was compared with each other cluster by Spearman correlation, which highlighted the similarity of previously Li CR candidate cluster with organoid CR cluster (ρ = 0.849). Embedding of organoid and glutamatergic neuron Li subset was performed with integration using Harmony (harmonypy v0.0.10) on 30 principal components computed from the top 2,000 batch-aware highly variable genes. Visualization of datasets projection and overlap in UMAP was performed, and overlap between organoid CR cluster and Li CR cluster was quantified by using neighbor enrichment (k=30) calculation, assessed for statistical significance via a permutation test (fold enrichment vs. pool background = 21.56x; enrichment over the null distribution mean = 116.02x; p<0.0001 at the 10,000-permutation floor). For CR subtype assignment, the organoid’s four annotated CR subtype labels (Immature CR, TP73+NFIX+ CR, TP73+PBX3+ CR, TP73− CR) were transferred onto Cluster 15 cells (n=247) via Seurat’s FindTransferAnchors/TransferData workflow (default pcaproject mode; Stuart et al., 2019): PCA (30 dimensions, full shared gene set post mitochondrial/ribosomal filtering) was fit on the organoid reference only, and query cells were projected into that fixed space without re-fitting. Each query cell was assigned the reference subtype with the highest anchor-weighted vote among mutual-nearest-neihgbors anchors (predicted.id), with Seurat’s prediction.score.max reported as the confidence score (k.weight = 50, Seurat default). Most Cluster 15 cells were assigned TP73+NFIX+ CR identity (67.2%), followed by TP73− CR (25.1%) and TP73+PBX3+ CR (7.7%); no cells were assigned Immature CR identity (0%).

### scRNAseq analysis of human embryonic brain atlas (Braun) dataset

First, different metadata columns for cell type annotations were examined in order to find an annotation level of cell populations that comprised Cajal Retzius cells in the Telencephalon subset of Braun atlas. However, no annotation was found. Therefore, extraction of Neurons from the region Cortex from Telencephalon object from Braun original atlas dataset was performed (CellClass == ‘Neuron’ AND Subregion == ‘Cortex’; 73,194 of 377,022 cells retained). Afterwards, the cortical telencephalic neurons subset was processed following standard single cell pipeline (2,000 highly variable genes, scaling, 30 principal components, 15 nearest neighbors) and Leiden clustering at resolution 1.0 (21 clusters) was performed. From that resolution, DEGs in each cluster were ranked (Wilcoxon rank-sum test) and ModuleScore based on the CR markers RELN, TBR1, TP73 and CALB2 was performed. Clusters were evaluated based on high CR score, low or absent expression of FOXG1, and high rank of DEGs for CR markers (RELN, TBR1, TP73 and CALB2). The identified cluster was labeled as Braun CR candidate cluster (Cluster 19). Then, average gene expression was calculated for each cluster in both datasets on the shared set of highly variable genes, computed separately per dataset and intersected. Each of the cluster was compared with each other by the statistical analysis of Spearman, which highlighted the similarity of previously Braun CR candidate cluster with organoid CR cluster (ρ = 0.646). Afterwards, embedding of organoid and cortical telencephalic neuron Braun subset was performed with integration using Harmony (harmonypy v0.0.10) on 30 principal components computed from the top 2,000 batch-aware highly variable genes. Visualization of datasets projection and overlap in UMAP was performed, and overlap between organoid CR cluster and Braun CR cluster was quantified by using neighbor enrichment (k=30) calculation, assessed for statistical significance via a permutation test (fold enrichment vs. pool background = 3.02x; enrichment over the null distribution mean = 4.42x; p<0.0001 at the 10,000-permutation floor). For CR subtypes fate assignation, PCA-projection knn label transfer was performed assigning the TP73- subtype to the majority of the sample. TP73 average gene expression and percentage of cells expressing TP73 was assessed, finding low levels of TP73 in the whole Braun dataset. Therefore, TP73 gene expression and percentage of cells expressing TP73 were compared with Li and Eze datasets, finding that TP73 expression levels were significantly different, indicating a technical artifact of the Braun dataset where TP73 was poorly captured, leading to the conclusion that resolving CR subtypes was not possible in the Braun dataset.

### scRNAseq analysis of human embryonic brain atlas (Eze) dataset

For the Eze dataset, raw samples from the regions of interest (label varies as telencephalon, cortex or forebrain depending on the timepoint) were merged into a single object (52,570 cells) gathering telencephalon and early stages of cortex. QC and normalization were performed according to standard guidelines (cells with fewer than 200 genes dropped, genes expressed in fewer than 3 cells dropped). The sample was clustered (Leiden clustering, resolution 0.8, 30 PCs, 2000 HVGs, batch-aware HVG selection by sample). Four module scores (score_genes) were computed per cell for Progenitor (”SOX2”, “PAX6”, “VIM”, “HES1”, “NES”), IPC (”EOMES”, “NEUROG2”), Neuron (”STMN2”, “DCX”, “TUBB3”, “RBFOX3”, “SYT1”) and Mesenchymal (”COL1A1”, “PDGFRA”, “DCN”, “COL3A1”). Clusters with the highest score in Neuron of all four scores were labeled as Neuron-like clusters and extracted into a separate object (2,689 cells) for downstream analysis. Within this neuronal population, standard subclustering procedure was applied (Leiden clustering, resolution 1.0, 30 PCs, 2000 HVGs, batch-aware). Using this clustering, DEGs in each cluster were ranked (Wilcoxon rank-sum test) and ModuleScore based on the CR markers RELN, TBR1, TP73 and CALB2 was computed. Clusters were evaluated based on high CR score, low or absent expression of FOXG1, and high rank of DEGs for CR markers (RELN, TBR1, TP73 and CALB2). Cluster 11 presented the highest score in each requirement confirming it as the Eze CR candidate cluster. Average gene expression was then calculated for each cluster in both datasets on the shared set of highly variable genes, computed separately per dataset and intersected (organoid and Eze datasets). Each of the clusters was compared with each other by the Spearman correlation, which highlighted the similarity of previously CR candidate cluster with organoid CR cluster (ρ = 0.758). Afterwards, embedding of organoid and neuron Eze subset was performed with integration using Harmony (harmonypy v0.0.10) on 30 principal components computed from the top 2,000 batch-aware highly variable genes. Visualization of datasets projection and overlap in UMAP was performed, and overlap between organoid CR cluster and Eze CR cluster was quantified by using neighbor enrichment (k=30) calculation, assessed for statistical significance via a permutation test (fold enrichment vs. pool background = 2.31x; enrichment over the null distribution mean = 21.84x; p<0.0001 at the 10,000-permutation floor). For CR subtypes assignment, given the small size of the Eze CR candidate cluster (n=37), per-cell subtype assignment via label transfer was not attempted, as individual-cell classification into four subtype categories would not be statistically reliable. Instead, a pooled correlation and marker-based check (**Table S29, S30**) showed comparably strong correlation to all four organoid CR subtypes, without resolving subtype-level specificity at this sample size.

### Statistical analysis

Statistical comparisons of MAP2+ and SOX2+ tissue area were performed in GraphPadPrism (version 9.4.0) using Kruskal-Wallis test, followed by Dunn’s multiple comparisons test as the post-hoc. For quantifications, n refers to individual organoids from two independent experimental repeats (batches).Small number of batched, per-batch sample size and batch-level variability is noted as a limitation. P-value was set at 0.05 for significance. Statistical procedures for scRNAseq-derived comparisons (Spearman correlation and permutation-based enrichment testing) are described in their respective paragraphs.

### *Software and data availability* (version numbers, accessions, GitHub/GEO)

Single-cell RNA-sequencing data generated in this study have been deposited in the Gene Expression Omnibus under accession GSE349065. Processed data and analysis code are available at [https://github.com/Elena-RB/Cajal-Retzius-cell-in-cerebral-organoids/tree/main]. Reference datasets used for cross-validation are publicly available.

Braun et al. (2023) fetal brain atlas (EGA: EGAD00001004107; processed data and code: https://github.com/linnarsson-lab/developing-human-brain/

Eze et al. (2021) fetal brain atlas processed data

https://cells-test.gi.ucsc.edu/?ds=early-brain

Li et al. (2023) fetal brain atlas processed data

https://ngdc.cncb.ac.cn/omix/release/OMIX005402

HNOCA (He et al., 2024):

Zenodo [10.5281/zenodo.11203684].

### Declaration of AI use

Claude (Sonnet 5) was used to generate a Python script to extract cells from atlas datasets, and to generate the script for analysis of organoid vs atlas comparison. Copilot was used to detect errors in R scripts for scRNAseq analysis, and to format references. Claude and Copilot were used to edit the text of the manuscript (grammar, text readability). Claude (Sonnet 5) was used to prepare the Github repository, and to re-edit and discard unused code in the final analysis.

## Acknowledgements

The authors acknowledge Paula Longás Calvo for her help in the implementation of QC for the scRNAseq analysis. We thank Astrid Deryckere, Federico Pestana, Paula Longás Calvo, Mark Lassnig, Jorge Barrasa Fano and Gonzalo Pérez Mitta for helpful discussions.

## Supplementary Figures

**Supplementary Figure 1.**
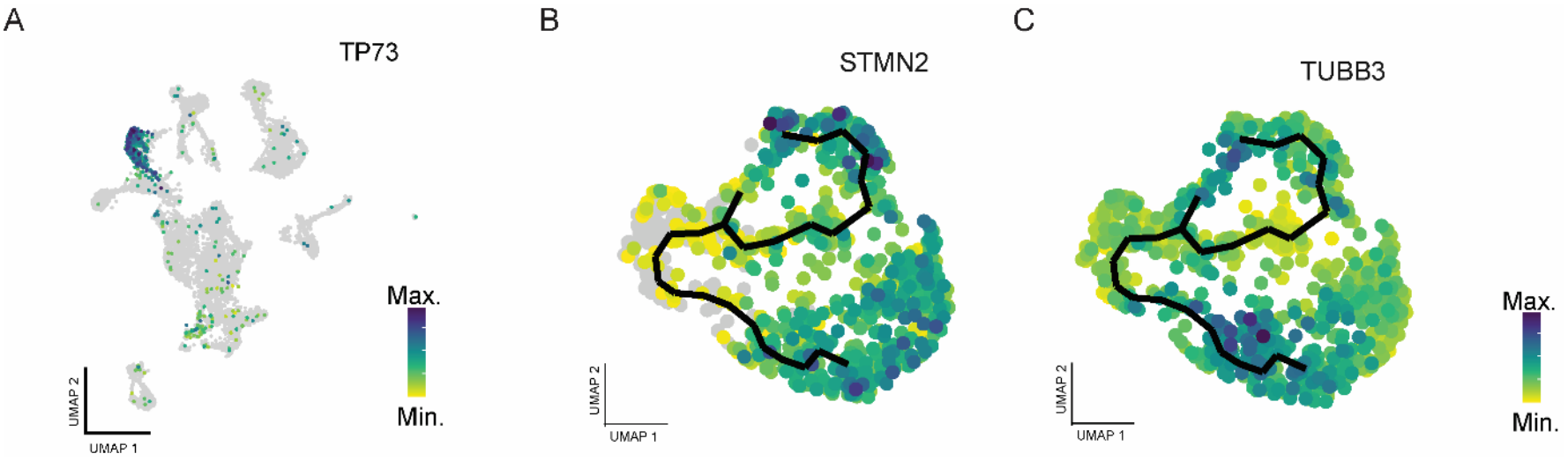
A. UMAP of TP73 expression in this study organoid dataset. Scale ranges between minimum value of expression in yellow to maximum level of expression in dark blue. B-C. UMAP of STMN2 (B) and TUBB3 (C) expression in the CR population. Scale ranges between minimum value of expression in yellow to maximum level of expression in dark blue.

**Supplementary Figure 2.**
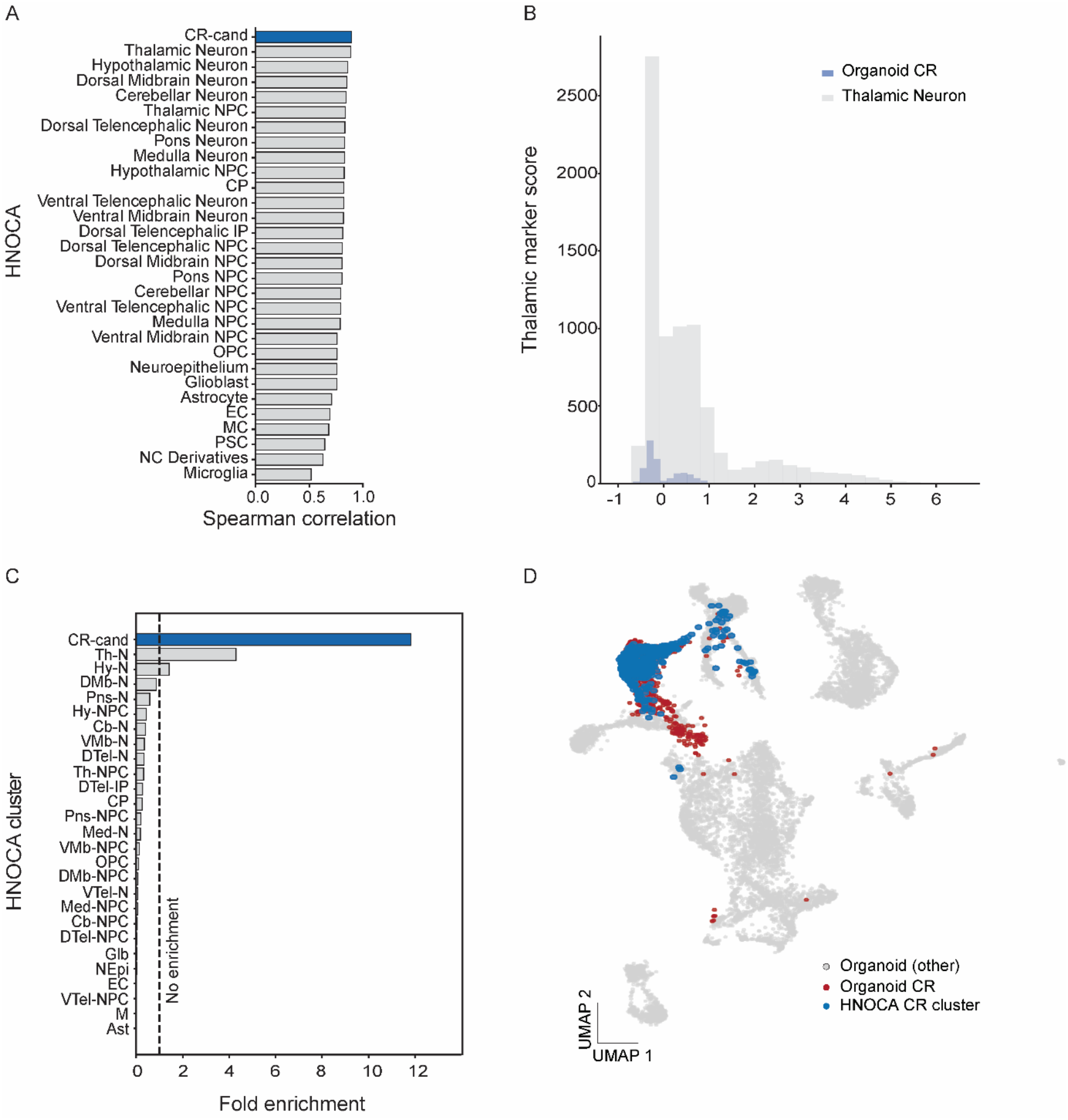
A. Spearman correlation values between organoid CR cluster and each HNOCA cluster average gene expressions. HNOCA CR cluster highlighted in blue. B. Thalamic marker score comprised of average gene expression of GBX2/OTX2/TCF7L2/LHX9/SHOX2 for cells from CR cluster (blue) and from Thalamic Neuron cluster (grey). C. Neighbor fold-enrichment of organoid CR cluster compared to HNOCA clusters. Dashed line at fold-enrichment value of 1. CR HNOCA cluster labeled in blue. D. UMAP overlay of organoid dataset (grey), organoid CR cluster (red), HNOCA CR cluster (blue) projected via PCA-projection.

**Supplementary Figure 3.**
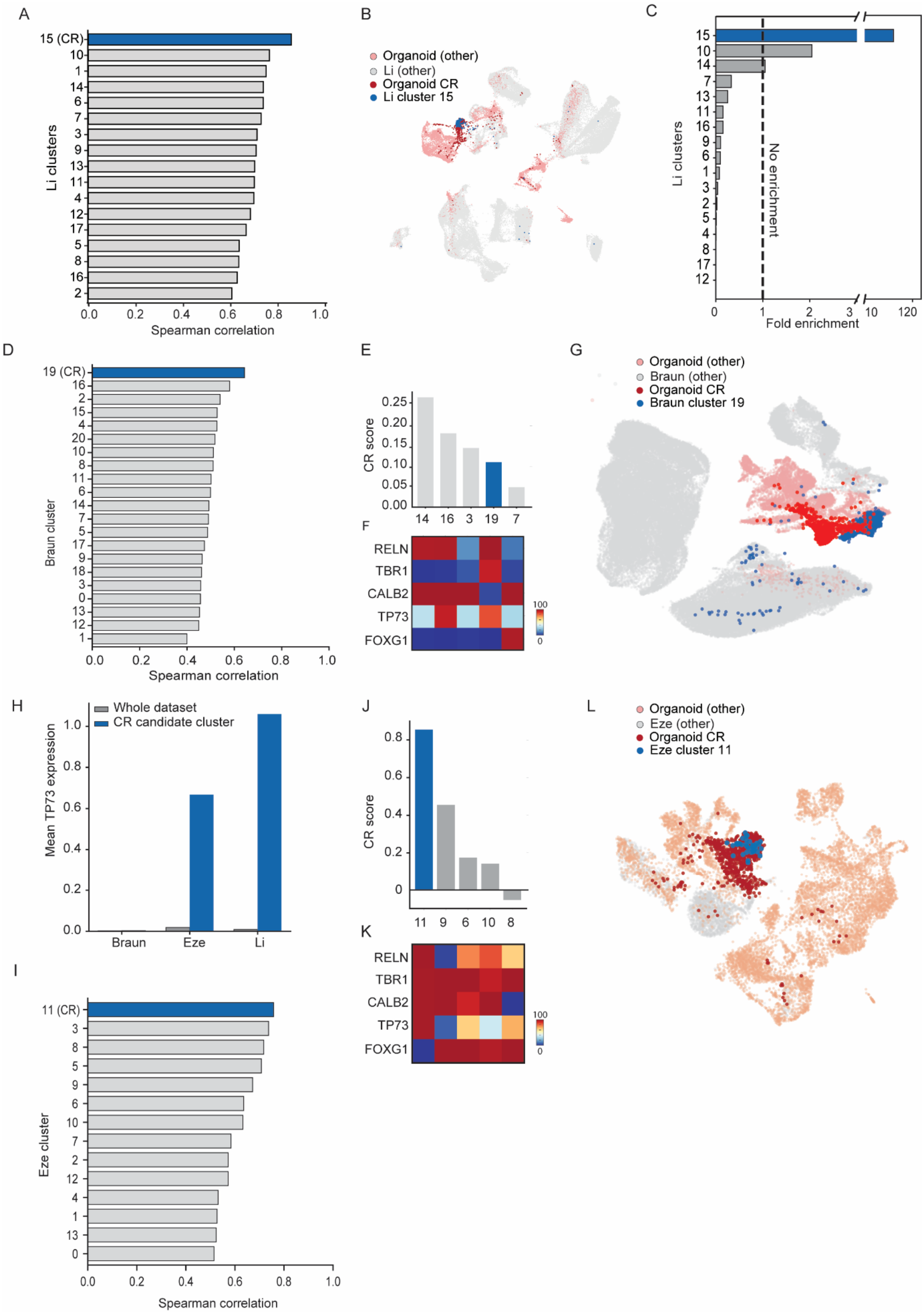
A. Spearman correlation values between the average gene expression of organoid CR cluster and each Li cluster. Li cluster 15 cluster highlighted in blue. B. UMAP of joint-embedded organoid dataset (light red) within the Li dataset (in grey), with organoid CR cluster (dark red), and Li cluster 15 (blue). C. Quantification of organoid CR neighbor enrichment (k=30) with Li clusters (116.02-fold-enrichment over permutation null, p = 0.0001, n=10,000 permutations). Dashed line at fold-enrichment value of 1. CR cluster 15 labeled in blue. D. Spearman correlation values on average gene expression between the organoid CR cluster and each Braun clusters. Braun cluster 19 cluster highlighted in blue. E. Top 5 highest clusters of module CR score (RELN/TBR1/CALB2/TP73), with cluster 19 labeled in blue. F. Heatmap of DEG ranking for CR markers (RELN/TBR1/CALB2/TP73), with red indicating high ranking, blue indicating low ranking. G. Harmony joint-embedded UMAP of Braun and organoid datasets, Braun cells (grey), organoid cells (light red), Braun CR cluster (blue) and CR organoid cells (dark red). H. Mean TP73 expression in the three human fetal datasets. Whole dataset expression labeled in grey, and CR cluster expression labeled in blue. I. Spearman correlation values on average gene expression between the organoid CR cluster and each Eze clusters. Eze cluster 11 cluster highlighted in blue J. Top 5 highest clusters of module CR score (RELN/TBR1/CALB2/TP73), with cluster 11 labeled in blue. K. Heatmap of DEG ranking for CR markers (RELN/TBR1/CALB2/TP73) (same color coding as in E). L. Harmony joint-embedded UMAP of Eze and organoid datasets, Eze cells (grey), organoid cells highlighted (light red), Eze CR cluster (blue) and CR organoid cells (dark red).

## References

1. Alcántara, S. et al. (1998) ‘Regional and Cellular Patterns of reelin mRNA Expression in the Forebrain of the Developing and Adult Mouse’, 18(19), pp. 7779–7799.

2. Amin, N.D. et al. (2025) ‘Generating human neural diversity with a multiplexed morphogen screen in organoids’, 31(12), pp. 1831–1846. Available at: 10.1016/j.stem.2024.10.016.Generating.

3. Anstötz, M. et al. (2014) ‘Morphology, input–output relations and synaptic connectivity of Cajal– Retzius cells in layer 1 of the developing neocortex of CXCR4-EGFP mice’, Brain Structure and Function, 219(6), pp. 2119–2139. Available at: 10.1007/s00429-013-0627-2.

4. Barber, M. et al. (2015) ‘Migration speed of Cajal-Retzius cells modulated by vesicular trafficking controls the size of higher-order cortical areas’, Current Biology, 25(19), pp. 2466–2478. Available at: 10.1016/j.cub.2015.08.028.

5. Bhaduri, A. et al. (2020) ‘Cell stress in cortical organoids impairs molecular subtype specification’, Nature, 578(7793), pp. 142–148. Available at: 10.1038/s41586-020-1962-0.

6. Bielle, F. et al. (2005) ‘Multiple origins of Cajal-Retzius cells at the borders of the developing pallium’, Nature Neuroscience, 8(8), pp. 1002–1012. Available at: 10.1038/nn1511.

7. Booler, H.S. et al. (2016) ‘Degree of Cajal–Retzius Cell Mislocalization Correlates with the Severity of Structural Brain Defects in Mouse Models of Dystroglycanopathy’, Brain Pathology, 26(4), pp. 465–478. Available at: 10.1111/bpa.12306.

8. Braun, E. et al. (2022) ‘Comprehensive cell atlas of the first-trimester developing human brain’, bioRxiv, p. 2022.10.24.513487. Available at: https://www.biorxiv.org/content/10.1101/2022.10.24.513487v1%0Ahttps://www.biorxiv.org/content/10.1101/2022.10.24.513487v1.abstract.

9. Cameron, D. et al. (2023) ‘Archival Report Single-Nuclei RNA Sequencing of 5 Regions of the Human Prenatal Brain Implicates Developing Neuron Populations in Genetic Risk for Schizophrenia’, pp. 157–166. Available at: 10.1016/j.biopsych.2022.06.033.

10. Cao, J. et al. (2019) ‘The single-cell transcriptional landscape of mammalian organogenesis’, Nature, 566(7745), pp. 496–502. Available at: 10.1038/s41586-019-0969-x.

11. Causeret, F. et al. (2021) ‘The multiple facets of Cajal-Retzius neurons’, Development (Cambridge), 148(11). Available at: 10.1242/DEV.199409.

12. Elorriaga, V., Pierani, A. and Causeret, F. (2023) ‘Cajal-retzius cells: Recent advances in identity and function.’, Current opinion in neurobiology, 79, p. 102686. Available at: 10.1016/j.conb.2023.102686.

13. Eze, U.C. et al. (2021) ‘Single-cell atlas of early human brain development highlights heterogeneity of human neuroepithelial cells and early radial glia’, Nature Neuroscience, 24(April). Available at: 10.1038/s41593-020-00794-1.

14. Fan, X. et al. (2018) ‘Spatial transcriptomic survey of human embryonic cerebral cortex by single-cell RNA-seq analysis’, Cell Research [Preprint], (May). Available at: 10.1038/s41422-018-0053-3.

15. Fan, X. et al. (2020) ‘Single-cell transcriptome analysis reveals cell lineage specification in temporal-spatial patterns in human cortical development’, 9(August), pp. 1–15.

16. González-gómez, M. and Meyer, G. (2014) ‘Dynamic expression of calretinin in embryonic and early fetal human cortex’, 8(June), pp. 1–12. Available at: 10.3389/fnana.2014.00041.

17. Griveau, A. et al. (2010) ‘A novel role for Dbx1-derived Cajal-Retzius cells in early regionalization of the cerebral cortical neuroepithelium’, PLoS Biology, 8(7). Available at: 10.1371/journal.pbio.1000440.

18. Hanashima, C. et al. (2007) ‘The role of Foxg1 and dorsal midline signaling in the generation of Cajal-Retzius subtypes’, Journal of Neuroscience, 27(41), pp. 11103–11111. Available at: 10.1523/JNEUROSCI.1066-07.2007.

19. Hao, Y. et al. (2024) ‘Dictionary learning for integrative, multimodal and scalable single-cell analysis’, Nature Biotechnology, 42(2), pp. 293–304. Available at: 10.1038/s41587-023-01767-y.

20. He, Z. et al. (2024) ‘An integrated transcriptomic cell atlas of human neural organoids’, 635(November). Available at: 10.1038/s41586-024-08172-8.

21. Hevner, R.F. et al. (2001) ‘Tbr1 Regulates Differentiation of the Preplate and Layer 6’, 29, pp. 353– 366.

22. Hevner, R.F. et al. (2003) ‘Cajal – Retzius cells in the mouse : transcription factors, neurotransmitters, and birthdays suggest a pallial origin’, 141, pp. 39–53.

23. Kadoshima, T. et al. (2013) ‘Self-organization of axial polarity, inside-out layer pattern, and species-specific progenitor dynamics in human ES cell-derived neocortex’, Proceedings of the National Academy of Sciences of the United States of America, 110(50), pp. 20284–20289. Available at: 10.1073/pnas.1315710110.

24. Kanton, S. et al. (2019) ‘Organoid single-cell genomic atlas uncovers human-specific features of brain development’, Nature, 574, pp. 496–502.

25. Korsunsky, I. et al. (2020) ‘Fast, sensitive and accurate integration of single-cell data with Harmony’, Nature Methods, 16(12), pp. 1289–1296. Available at: 10.1038/s41592-019-0619-0.Fast.

26. Lancaster, M.A. et al. (2013) ‘Cerebral organoids model human brain development and microcephaly’, Nature, 501(7467), pp. 373–379. Available at: 10.1038/nature12517.

27. Lancaster, M.A. and Knoblich, J.A. (2014) ‘Organogenesisin a dish: Modeling development and disease using organoid technologies’, Science. American Association for the Advancement of Science. Available at: 10.1126/science.1247125.

28. Li, Y. et al. (2023) ‘Spatiotemporal transcriptome atlas reveals the regional specification of the developing human brain’, Cell, pp. 1–18. Available at: 10.1016/j.cell.2023.11.016.

29. Loo, L. et al. (2019) ‘Single-cell transcriptomic analysis of mouse neocortical development’, Nature Communications, 10(1), pp. 1–11. Available at: 10.1038/s41467-018-08079-9.

30. López-mengual, A. et al. (2022) ‘Involvement of Mechanical Cues in the Migration of Cajal-Retzius Cells in the Marginal Zone During Neocortical Development’, 10(May), pp. 1–16. Available at: 10.3389/fcell.2022.886110.

31. Marin-Padilla, M. and Marin-Padilla, T.M. (1982) ‘Origin, prenatal development and structural organization of layer I of the human cerebral (motor) cortex -A Golgi study’, Anatomy and Embryology, 164(2), pp. 161–206. Available at: 10.1007/BF00318504.

32. McGinnis, C.S., Murrow, L.M. and Gartner, Z.J. (2019) ‘DoubletFinder: Doublet Detection in Single-Cell RNA Sequencing Data Using Artificial Nearest Neighbors’, Cell Systems, 8(4), pp. 329–337.e4. Available at: 10.1016/j.cels.2019.03.003.

33. Meyer, G. et al. (2000) *Embryonic and Early Fetal Development of the Human Neocortex*.

34. Meyer, G. et al. (2002) ‘Expression of p73 and Reelin in the Developing Human Cortex’, Journal of Neuroscience, 22(12), pp. 4973–4986. Available at: 10.1523/jneurosci.22-12-04973.2002.

35. Meyer, G. (2010) ‘Building a human cortex: The evolutionary differentiation of Cajal-Retzius cells and the cortical hem’, Journal of Anatomy, 217(4), pp. 334–343. Available at: 10.1111/j.1469-7580.2010.01266.x.

36. Meyer, G. and González-Gómez, M. (2018a) ‘The heterogeneity of human Cajal-Retzius neurons’, Seminars in Cell and Developmental Biology. Elsevier Ltd, pp. 101–111. Available at: 10.1016/j.semcdb.2017.08.059.

37. Meyer, G. and González-Gómez, M. (2018b) ‘The Subpial Granular Layer and Transient Versus Persisting Cajal-Retzius Neurons of the Fetal Human Cortex’, Cerebral Cortex, 28(6), pp. 2043–2058. Available at: 10.1093/cercor/bhx110.

38. Meyer, G. and González-Hernández, T. (1993) ‘Developmental changes in layer I of the human neocortex during prenatal life: A DiI-tracing and AChE and NADPH-d histochemistry study’, Journal of Comparative Neurology, 338(3), pp. 317–336. Available at: 10.1002/cne.903380302.

39. Miquelajáuregui, A. et al. (2010) ‘LIM-homeobox gene Lhx5 is required for normal development of Cajal-Retzius cells’, Journal of Neuroscience, 30(31), pp. 10551–10562. Available at: 10.1523/JNEUROSCI.5563-09.2010.

40. Moreau, M.X. et al. (2021) ‘Single-cell transcriptomics of the early developing mouse cerebral cortex disentangle the spatial and temporal components of neuronal fate acquisition’, Development (Cambridge), 148(14), pp. 1–15. Available at: 10.1242/DEV.197962.

41. Nowakowski, T.J. et al. (2017) ‘Spatiotemporal gene expression trajectories reveal developmental hierarchies of the human cortex.’, 358(6368), pp. 1318–1323. Available at: 10.1126/science.aap8809.Spatiotemporal.

42. Palla, G. et al. (2022) ‘Squidpy: a scalable framework for spatial omics analysis’, Nature Methods, 19(2), pp. 171–178. Available at: 10.1038/s41592-021-01358-2.

43. Paulsen, B. et al. (2022) ‘Shared Neuron Classes’, 602(7896), pp. 268–273. Available at: 10.1038/s41586-021-04358-6.Autism.

44. Pesold, C. et al. (1998) ‘Reelin is preferentially expressed in neurons synthesizing γ-aminobutyric acid in cortex and hippocampus of adult rats’, Proceedings of the National Academy of Sciences of the United States of America, 95(6), pp. 3221–3226. Available at: 10.1073/pnas.95.6.3221.

45. Powers, W.R. et al. (2004) ‘Foxg1 Suppresses Early Cortical’, 303(January), pp. 56–59.

46. Qian, X. et al. (2016) ‘Brain-Region-Specific Organoids Using Mini-bioreactors for Modeling ZIKV Exposure’, Cell, 165(5), pp. 1238–1254. Available at: 10.1016/j.cell.2016.04.032.

47. Ramos, S.I. et al. (2022) ‘An atlas of late prenatal human neurodevelopment resolved by single-nucleus transcriptomics’, Nature Communications, 13(1), pp. 1–18. Available at: 10.1038/s41467-022-34975-2.

48. Rice, D. and Curran, T. (2001) ‘Role of the Reelin signaling pathway in Central Nervous System development’, Annual Review of Neuroscience, 24, pp. 1005–039.

49. Rio, J.A. et al. (1995) ‘Glutamate-like Immunoreactivity and Fate of Cajal-Retzius Cells in the Murine Cortex as Identified with Calretinin Antibody’, 50.

50. Ruiz-Reig, N. et al. (2017) ‘Lateral Thalamic Eminence: A Novel Origin for mGluR1/Lot Cells’, Cerebral Cortex, 27(5), pp. 2841–2856. Available at: 10.1093/cercor/bhw126.

51. Salmon, I. et al. (2022) ‘Engineering neurovascular organoids with 3D printed microfluidic chips’, Lab on a Chip, 22(8), pp. 1615–1629. Available at: 10.1039/d1lc00535a.

52. Satija, R. et al. (2015) ‘Spatial reconstruction of single-cell gene expression data’, Nature Biotechnology, 33(5), pp. 495–502. Available at: 10.1038/nbt.3192.

53. Soriano, E. and Del Río, J.A. (2005) ‘The cells of cajal-retzius: Still a mystery one century after’, Neuron, 46(3), pp. 389–394. Available at: 10.1016/j.neuron.2005.04.019.

54. Stuart, T. et al. (2019) ‘Comprehensive Integration of Single-Cell Data’, Cell, 177(7), pp. 1888–1902.e21. Available at: 10.1016/j.cell.2019.05.031.

55. Takiguchi-Hayashi, K. et al. (2004) ‘Generation of Reelin-Positive Marginal Zone Cells from the Caudomedial Wall of Telencephalic Vesicles’, Journal of Neuroscience, 24(9), pp. 2286–2295. Available at: 10.1523/JNEUROSCI.4671-03.2004.

56. Trapnell, C. et al. (2014) ‘The dynamics and regulators of cell fate decisions are revealed by pseudotemporal ordering of single cells’, Nature Biotechnology, 32(4), pp. 381–386. Available at: 10.1038/nbt.2859.

57. Uzquiano, A. et al. (2022) ‘Proper acquisition of cell class identity in organoids allows definition of fate specification programs of the human cerebral cortex’, Cell, pp. 3770–3788. Available at: 10.1016/j.cell.2022.09.010.

58. Velasco, S., Paulsen, B. and Arlotta, P. (2019) ‘Highly reproducible human brain organoids recapitulate cerebral cortex cellular diversity’, Nature, 570(7762), pp. 523–527. Available at: 10.1038/s41586-019-1289-x.Individual.

